# Nanoscopic filtration of Alzheimer’s proteins in biofluids

**DOI:** 10.64898/2026.11.30.770342

**Authors:** Malisa Vittoria Mantonico, Dorothea Pinotsi, Peter Niraj Nirmalraj

**Affiliations:** Transport at Nanoscale Interfaces Laboratory, Swiss Federal Laboratories for Materials Science and Technology, Dübendorf, CH-8600, Switzerland; Scientific Center for Optical and Electron Microscopy, ETH Zürich, Zürich, CH-8093, Switzerland

**Keywords:** amyloid beta, dialysis, atomic force microscopy, fluorescence microscopy, Alzheimer’s disease

## Abstract

To be able to isolate and characterize amyloid β (Aβ) and tau protein aggregates according to their size and shape in human samples is central to clarify their role in neurodegenerative processes. This paper demonstrates a filtration method using a microdialyzer to isolate soluble from insoluble Aβ-40, Aβ-42 and tau protein aggregates directly in cerebrospinal fluid (CSF) of patients diagnosed with vascular dementia and Alzheimer’s disease. The filtered protein aggregates were characterized at the ensemble-level using absorbance spectroscopy, at a single particle level using stochastic optical reconstruction microscopy (STORM) and at the nanoscale using atomic force microscopy. The molecular heterogeneity of the disease-associated species was quantified using a combined colocalization analysis of the reconstructed STORM maps. Based on the nanoscopic differences in particle sizes, we evidenced that the microdialyzer effectively filters the lower molecular weight components (monomers, annular oligomers) into chamber 1 and the larger counterparts (protofibrils, mature fibrils) into chamber 2. Interestingly, we detected an often elusive class of toxic biomarkers, nanometer sized annular-shaped amyloid oligomers in chamber 1 when CSF from AD patient were subjected to the filtration process. Our findings confirm that it is now possible to (i) enrich amyloids within a specific size profile in human CSF medium, (ii) reduce background noise from abundant, non-pathogenic larger particles and (iii), improve sensitivity of analytical throughput. By enabling the controlled enrichment of specific fluid biomarkers together with multiscale imaging, this scalable approach has the potential to improve disease stratification and facilitate the identification of new therapeutic targets related to Alzheimer’s disease pathology.

## Introduction

Proteins are rendered pathological when their normal physiological functions are impaired by alterations in their molecular structure. Pathological proteins can disrupt normal cellular processes, and their accumulation in brain tissue is a defining feature of dementia, including Alzheimer’s disease (AD), vascular dementia (VaD), frontotemporal and Lewy body dementia. Among these subtypes, AD is the prevalent form, accounting for approximately 60% of dementia cases^1^, and therefore the most studied neurological disorder. AD exemplifies the central role of proteinopathies in pathogenesis of neurodegeneration. The principal components of dense plaque deposits found in the brains of AD patients are protein aggregates, primarily composed of amyloid-β (Aβ)^2^ and tau proteins^3^. Currently, the clinical diagnosis of AD relies on brain imaging, cognitive assessments, and fluid biomarkers reflecting the content of Aβ plaques (A), tau pathology (T) and neurodegeneration (N). In particular, biomarker analysis based on the A-T-N classification includes the quantification of the two major Aβ isoforms, Aβ-42 and Aβ-40, comprising 42 and 40 amino acid residues, respectively, as well as measurements of native and post-translationally modified tau and neurofilament light chain protein in cerebrospinal fluid (CSF). These well-established biomarkers are quantified in CSF with high selectivity and sensitivity, and when combined with brain imaging, they increase the diagnostic accuracy of AD to approximately 90%^4^. Beyond their diagnostic value, CSF protein biomarkers have also enabled the development of less invasive, blood-based assays for the quantification of Aβ and tau proteins^5^. Although amyloid plaque accumulation is considered a signature in AD pathogenesis, plaque burden alone correlates poorly with disease progression and cognitive decline. This observation has been consistent with the outcome of clinical trials of anti-amyloid antibodies, including Aducanumab^6^ and Lecanemab^7^, which demonstrated substantial reductions in cerebral amyloid burden but only modest cognitive improvements. Thus, amyloid-targeted interventions alone may not be sufficient for achieving meaningful therapeutic efficacy.

In recent years, studies from animal models and AD patients suggest that soluble protein aggregates of Aβ, including oligomers (10 – 100 kDa) and protofibrils (fibrils with nodular morphology), represent the primary neurotoxic species and are better predictors of cognitive decline^8–10^. Oligomeric species of Aβ are formed during early stages of protein aggregation and display diverse sizes (5 -50 nm) and morphologies (i.e spherical and annular) that disrupt cellular homeostasis through mechanisms including membrane permeabilization and synaptic dysfunction^11, 12^. They are approximately 3–10 nm in diameter (corresponding to molecular weights of 10 – 100 kDa), as revealed by electron and atomic force microscopy (AFM)^13^, and appear alongside intermediate structures such as protofibrils, fibrils and amorphous aggregates^14–16^. Structural analyses of patient-derived proteins obtained from CSF have demonstrated the enrichment of small, soluble Aβ aggregates in individuals with mild cognitive impairment (MCI), while finding predominantly fibrils in patients with advanced AD exhibiting enhanced neuroinflammatory responses^17^. Although this finding points to an association between Aβ morphology and stage of neurodegeneration, relevant evidence in this regard has been provided by AFM studies of protein aggregates in CSF of different patient groups, demonstrating that aggregate morphology can distinguish among AD, MCI due to AD, cognitive decline without amyloid pathology, and non-AD disorders ^18–21^. Therefore, detailed investigation of distinct protein aggregate morphologies, particularly at the nanometer scale, is warranted, because they may reflect different stages of disease progression and reveal pathological mechanisms that are specific to individual dementia subtypes, enabling thereby their early differentiation. Understanding how these structural transitions of pathological protein aggregates relate to neurodegenerative disease progression is therefore important to overcome the limitations of current biomarker-based diagnostics, which rely on detecting levels of Aβ, tau, and neurofilament light chain proteins but lack sufficient predictive and staging power. In this context, morphological characterization of protein assemblies at the single-molecule level becomes essential. Although high-resolution techniques such as cryogenic electron microscopy (Cryo-EM) and solid-state Nuclear Magnetic Resonance have yielded valuable models of amyloid fibrils, typically revealing cross-β architectures with multiple structural polymorphs^22, 23^, they are often not representative of patient-derived aggregates^24^. Consequently, the translational significance of atomic-resolution structures derived from in vitro-generated Aβ aggregates remains limited, both for AD staging and for elucidating relationships between fibril morphology and disease progression. Nonetheless, these extensively characterized in vitro systems continue to serve as valuable models for the development of diagnostic tools and targeted therapeutics.

Specifically, single-particle imaging techniques such as atomic force microscopy (AFM) and electron microscopy have been widely employed to directly visualize protein assemblies. These label-free methods enable characterization of amyloid morphology while preserving the native structural integrity of the aggregates; however, they lack the specificity required to distinguish between different amyloid species or tau isoforms in complex biofluids. Conversely, fluorescence-based imaging approaches can differentiate between amyloid isoforms ^25^but may perturb or incompletely represent native aggregate size distributions^26^. By providing complementary structural and molecular information, the combination of these techniques enables discrimination of protein aggregates based on both morphology and chemical identity. Consistent with this capability, a recent study employing AFM and super-resolution fluorescence microscopy demonstrated that Aβ-40 and Aβ-42 isoforms form morphologically distinct aggregates in the CSF of patients with AD^27^. Moreover, the fibrillar burden of α-synuclein in CSF and serum has been shown to correlate with disease severity in Parkinson’s Disease^28^. Together, these observations underscore the value of combining complementary imaging approaches to accurately characterize amyloid species in complex biological matrices, where both morphological and molecular information are required for reliable discrimination. Despite substantial progress, the field still lacks standardized methodologies for the characterization of protein biomarkers and the robust classification of their morphological heterogeneity in biofluids. Variability in analytical protocols and cohort selection contributes to inconsistent biomarker concentrations, resulting in substantial discrepancies in diagnostic test performance across laboratories. Accurate characterization of protein aggregate morphologies, especially soluble species at ultralow concentrations in biofluids, remains a formidable challenge due to their intrinsic structural heterogeneity, dynamic conformational landscapes, and scarcity.^29, 30^. An emerging strategy to address these challenges involves fractionation of protein aggregates for size selective analysis. Size exclusion chromatography, electrophoresis, and membrane-based filtration are among the most widely used fractionation techniques^31^. They have been employed not only to isolate soluble aggregates from insoluble ones but also to monitor aggregation kinetics, for example using Thioflavin T (ThT) fluorescence as a reporter of amyloid fibril formation^32^. Despite the utility of these techniques, several are limited in their ability to enable accurate size-dependent characterization of protein aggregates. Size-exclusion chromatography separates protein aggregates through transient interactions with the chromatographic matrix and requires several processing steps, including sample loading, column equilibration, and elution. The resulting sample dilution can perturb aggregate equilibrium and promote the dissociation of weakly associated or non-covalent assemblies. In addition, larger aggregates may become retained within the column, while species of similar size (e.g., dimers, trimers, or tetramers) may not be fully resolved. The resolution of size separation is similarly limited in gel electrophoresis, where migration depends not only on molecular size but also on charge-to-mass ratio, often necessitating denaturing conditions (e.g., SDS) to improve separation.

Furthermore, centrifugation-based methods, also suffer from similarly low resolution. Overall, the current fractionation techniques can perturb the sample due to extensive processing, during which native equilibria may be disrupted and the morphology and structural integrity of protein aggregates compromised^33, 34^. A major unmet need is the development of gentle, non-destructive, and highly selective methods capable of separating soluble Aβ oligomers from fibrillar intermediates in biofluids while preserving their native structure. Membrane-based size fractionation using a dialysis setup represents a promising approach to reduce sample heterogeneity without perturbing aggregate morphology. Unlike conventional separation techniques, dialysis-mediated filtration requires minimal sample processing and can enrich target analytes, thereby improving assay sensitivity while preserving specificity and minimizing artifacts associated with sample manipulation. It only requires a low sample volume, ranging from 25 µL to 1.5 mL, making it well suited for clinical sample preparation. As a result, this strategy has the potential to provide more reliable and reproducible measurements of protein aggregates in complex biological fluids. The importance of size-selective characterization of protein aggregates in biofluids becomes particularly evident when evaluating the therapeutic effects of anti-amyloid antibodies. Given their clinical efficacy at early stages of AD, agents such as donanemab are currently being evaluated in patients with early symptomatic AD and concomitant amyloid beta and tau pathology^35^. Although these antibodies are thought to preferentially target small, soluble aggregate species, there remains a limited understanding of how they interact with distinct aggregate morphologies. This gap in knowledge continues to impede the development of more effective therapeutics with reduced adverse effects. Moreover, the fate of these toxic species following antibody engagement is still largely unknown. In particular, it is unclear how antibody binding promotes aggregate clearance, alters aggregation pathways, remodels existing assemblies, or influences the generation of free oligomers capable of propagating toxicity. In this regard, recent studies employing AFM and infrared (IR) spectroscopy revealed that biosimilars of lecanemab and aducanumab differentially modulate in-vitro Aβ-42 aggregation through distinct binding mechanisms^36^. Notably, these findings indicate that aducanumab significantly reduced the formation of free Aβ-42 oligomers, whereas lecanemab had little effect on oligomer production but displayed specific binding along the entire length of Aβ-42 protofibrils. Extending these observations as well as other therapeutic related findings to biologically and clinically relevant settings requires nanoscopic filtration of disease-associated aggregates directly in biofluids to monitor therapeutic efficiency and responses of protein targets on anti-amyloid therapies.

Here, we demonstrate a microdialysis approach, routinely used for equilibrium binding measurements^37, 38^, to achieve size-selective isolation of Aβ and tau assemblies without denaturing them in biofluids. Commercially available cellulose-based membranes with a specification of 10 kDa cut-off were used throughout the study. First, using the microdialysis-mediated filtration approach we were able to carefully isolate small co-aggregated Aβ-40 and Aβ-42 oligomers between 2 -10 nm (both spherical and annular aggregates in chamber 1) from high-molecular weight protein aggregates (800 kDa – 1400 MDa)^39^ such as protofibrils and fibrils (in chamber 2) in physiological buffered salt solution. Next, the filtration approach was extended to isolate Aβ-40 and Aβ-42 oligomers and fibrils present in CSF of individuals clinically diagnosed with AD and VaD pathology. The protein aggregates in the respective chambers were characterized using AFM and Stochastic Optical Reconstruction Microscopy (STORM) at single-particle level resolution to assess the efficiency of the filtration technique. In addition to Aβ-40 and Aβ-42 proteins, tau aggregates in the filtered CSF samples were also visualized and quantified using STORM. Our findings show that microdialysis enables the resolution of distinct Aβ and tau morphologies in cerebrospinal fluid, yielding structural readouts that may facilitate biomarker discovery and therapeutic monitoring in neurodegenerative diseases. More broadly, our results position microdialysis as a minimally invasive, scalable sample-preparation strategy for the size-resolved structural characterization of protein assemblies in complex biological fluids.

## Results and Discussion

### Design and implementation of a dialysis-mediated filtration of amyloid aggregates

The dialysis set-up consists of a membrane placed inside a chamber body, creating two separate compartments: Chamber 1 (Ch-1), in which a reference solution, typically a physiological buffer salt solution, is transferred, and Chamber 2 (Ch-2) in which the sample of interest is added, as shown in schematic Figure 1a (objects shown not to scale). We utilized a cellulose membrane with a molecular weight cut-off (MWCO) of ∼10 kDa to separate small oligomeric assemblies from larger fibrillar aggregates. To assess the pore size distribution, we characterized the surface topography of the dialysis membrane using scanning electron microscopy (SEM). SEM images of the ∼10 kDa cellulose membrane revealed an interconnected fibrillar network, with pore diameters estimated to be below ∼50 nm (Figure S2, a). On this basis, we inferred that the membrane permits the passage of aggregates with characteristic dimensions below ∼50 nm. Next, we added Thioflavin T (ThT), a fluorescent dye commonly used to detect amyloid assemblies, to the reference solution in Ch-1 to determine the time required to reach dialysis equilibrium, defined as the time point in which the concentration of ThT becomes equal in both chambers, and to assess the retention of amyloid fibrils in the sample-containing Ch-2. The concentration of ThT was assessed by UV absorption at the peak maximum at 412 nm, whereas the fibril content was determined using fluorescence emission of ThT at approximately 480 nm. As a test sample, we generated aggregates from the Aβ-42 peptide, whose atomic structure is shown in red in Figure 1b (PDB code: 1Z0Q), using a phosphate-buffered saline (PBS) solution. Due to the high aggregation propensity of Aβ-42, oligomeric species and mature fibrils were readily formed within five days of incubation, as verified by AFM measurements and shown in Figure S3 a. For size distribution analysis, the size of Aβ-42 protein aggregates was determined from the measured height values in the AFM topographic images. The exact heights values corresponding of the resolved particle were extracted from the cross-sectional profile along the marker (white line), revealing distinct size ranges for spherical particles (20–25 nm) and fibrils (5–10 nm), as displayed in Figure S4 b. Analysis of ThT absorbance and fluorescence emission showed that dialysis for 48 h, although not sufficient to reach equilibrium (achieved only after 4 days; Figure S4 b), is still efficient in filtering spherical assemblies from the Aβ-42 aggregate solution (Figure S3 d). Moreover, Aβ-42 fibrils remained confined to Ch-2 throughout dialysis (until equilibrium), as evidenced by the enhanced fluorescence signal of fibril-bound ThT detected exclusively in Ch-2 after 4 days of dialysis (Figure S4 c). For size distribution analysis of spherical particles, we utilise the height as a reliable parameter as the height corresponds to the particle diameter and is independent of the geometry of the AFM tip. Instead, estimating the particle diameter directly from the width of the cross-sectional profile leads to an overestimation of the true diameter because the measured width is affected by AFM tip convolution^40^. Statistical analysis of the size distribution of the enriched spherical particles in Ch-1 revealed particle sizes ranging from ∼20 to 180 nm, with a mean diameter of approximately 40 nm ± 1 nm (n = 558) (Figure S3 f). In comparison, AFM measurements of the sample solution extracted from Ch-2 revealed the presence of Aβ-42 fibrils and fibril bundles, with no clear evidence of morphological perturbation (Figure S5 a-c). Overall, these results showcased that microdialysis can be used to filter oligomeric assemblies from Aβ-42 fibrils without perturbing their native structures.

**Figure 1:**
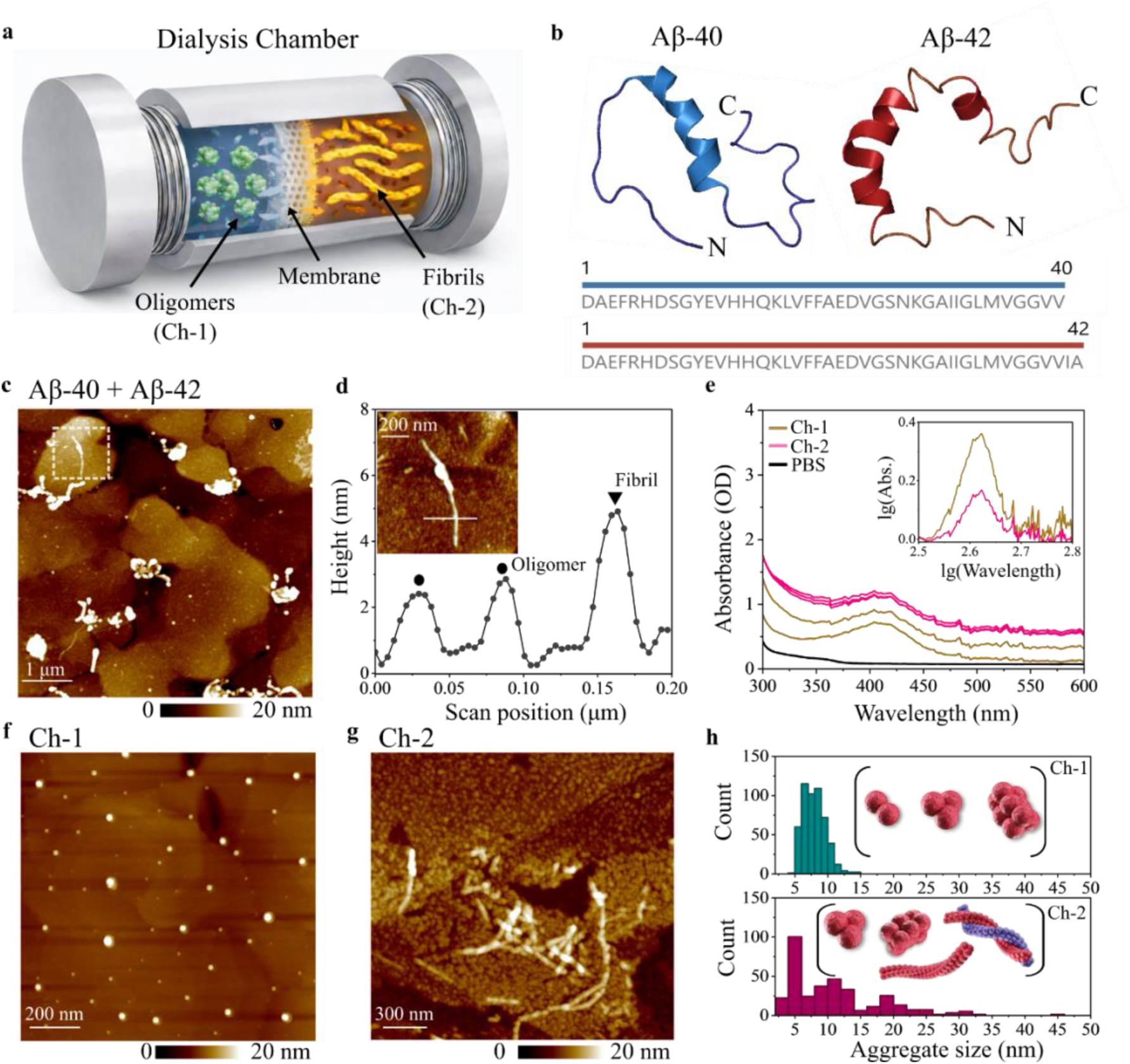
AFM-based characterization of filtered Aβ isoforms in solution. **a,** Schematic of the dialysis setup, in which a semipermeable membrane separates the system into two compartments, chamber 1 (Ch-1) and chamber 2 (Ch-2). **b,** Structural models of Amyloid beta 1-40 (Aβ-40, PDB: 2LFM) and Amyloid beta 1-42 (Aβ-42, PDB: 1Z0Q), with their respective amino acid sequences highlighted in blue and red. **c,** AFM image showing fibrillar and oligomeric species formed by co-aggregation of Aβ-40 and Aβ-42 in PBS. **d,** Cross-sectional height profile extracted from the inset in **c**, showing representative oligomeric (circle) and fibrillar (triangle) species. **e,** UV–vis absorption spectra of PBS and ThT in Ch-1 and Ch-2 following dialysis; inset, overlaid spectra after linear background subtraction displayed on a logarithmic scale. **f,** AFM image of spherical particles isolated in Ch-1. **g,** AFM image of fibril- and oligomer-enriched species isolated in Ch-2. **h,** Size distributions of aggregates detected in Ch-1 (mean = (8.0 ± 1.7) nm, n = 518) and Ch-2 (n = 118), highlighted in cyan and purple, respectively.

### AFM-based characterization of filtered Aβ-40 and Aβ-42 protein co-aggregates

Next, to determine whether dialysis-mediated filtration can separate Aβ protein aggregates based on size independently of their chemical composition, we applied the method to amyloid aggregates formed by the two most abundant Aβ isoforms in the brain, Aβ-40 and Aβ-42. Specifically, Aβ-40 and Aβ-42 were co-incubated at a 1:1 ratio in PBS for five days, giving rise to spherical particles and sparsely distributed short protein fibrils, as shown in the high resolution AFM image of Figure 1c. Cross-sectional analysis of a spatially magnified region showed that these protein assemblies exhibited dimensions of ∼3–6 nm (Figure 1d), consistent with the size range reported for oligomeric and protofibrillar Aβ species^11^. Comparison with the cross-sectional profile analysis of Aβ-42 aggregates further revealed that the spherical assemblies formed during co-aggregation were approximately one order of magnitude smaller (Figure 1d and Figure S3 b). The pronounced difference in oligomer size between pure and co-aggregated Aβ-42 is particularly important, as oligomer size is closely associated with cytotoxicity. Filtration therefore provides a means of separating and analysing oligomers according to their size. The aggregated Aβ-40/Aβ-42 sample was subjected to 48 h of dialysis, and the resulting aggregate morphology in the respective Ch-1 and Ch-2 were both analysed using UV absorption and fluorescence emission spectroscopy and AFM. The absorption curve of the physiological buffer (black line) in Figure 1e showed a low-intensity signal that contributed minimally to the absorption spectrum. The absorption curves measured in Ch-1 (yellow) and Ch-2 (magenta) in Figure 1e contain background signal primarily caused by light scattering from the present protein aggregates rather than true molecular absorption. We therefore followed previous reports showing that logarithmic transformation followed by linear background subtraction on UV absorption curves removes the light scattering contribution of protein aggregates^41^. The inset in Figure 1 e represents the averaged and background-subtracted absorption curves of Ch-1 (yellow) and Ch-2 (magenta). The absorption spectra show a peak at 412 nm indicating the presence of ThT (Figure 1e, inset). The higher absorption intensity in Ch-1 suggests a higher concentration of ThT indicating that only a small amount diffused through the membrane into the sample-containing Ch-2. Thus, 48 h of dialysis was not sufficient to establish equal concentrations of ThT in both chambers. Nevertheless, AFM topographs from Ch-1 solution revealed the predominance of spherical particles with dimensions of ∼5–15 nm, corresponding to oligomers (Figure 1f). In contrast, a heterogeneous population of spherical and fibrillar protein aggregates was detected in Ch-2 as shown in AFM image (Figure 1g). Statistical size distribution analysis of the spherical particles in Ch-1 resulted in a normal distribution, with a mean diameter of 8.0 nm ± 1.7 nm (cyan, Figure 1h), whereas the size distribution of aggregates identified in Ch-2 ranges between ∼2–50 nm (magenta, Figure 1h). These results demonstrate that size-based filtration by microdialysis conveniently separates morphologically distinct aggregates (spherical versus fibrillar), despite exhibiting similar height values, as determined by AFM. This enables size-selective characterization of representative oligomeric species originating from the unfiltered sample in Ch-1 and fibrillar aggregates enriched in Ch-2. The enrichment of both oligomeric and fibrillar species in separate chambers is key to interrogate amyloid proteins for their pathological role and response to pharmacological interventions. Other filtration and chromatography-based techniques are well designed for size separation but do guarantee analyte enrichment.

The efficiency of size separation determined by the methodological principle of the technique and the technical equipment. In the dialysis setup, osmotic transport provides the underlying mechanism, while the membrane’s selective permeability determines which particles can pass based on their size. We therefore investigated whether a membrane with a lower MWCO could facilitate the filtration of smaller particles in the co-aggregated sample. To this end, we used a ∼5 kDa commercially available cellulose acetate membrane. SEM imaging revealed a porous surface with well-defined pore diameters of ∼10–50 nm (Figure S2 b). Consistent with this pore-size distribution, spherical particles of ∼5–10 nm from co-aggregated Aβ samples were isolated in Ch-1 (Figure S6 c) which supports the results obtained with the ∼10 kDa membrane, despite the higher MWCO. These findings suggest that, in addition to the nominal MWCO, the surface topography of the material reveals the pore size architecture which defines the size range of particles that can permeate the membrane. However, the specific size dimension of filtered spherical particles can only be in part explained by the pore size distribution of the dialysis membrane. This may suggest that spherical particles in the original sample reach a specific size dimension which is a stable population before potentially transitioning to another morphology. Thus, the particle dimension of spherical aggregates in Ch-1 may reflect an oligomer population, whose formation and growth are governed by intrinsic factors, such as aggregation propensity, which in turn is isoform-specific and composition-dependent. For consistency, we used the cellulose membrane with ∼10 kDa MWCO throughout this study. Collectively, these results demonstrate that it is possible to extract a population of spherical assemblies within a morphological heterogenous sample in a size specific manner using a dialysis-based approach. Given the simplicity of the technique, the filtration efficiency is defined by the membrane’s permeability, and, unlike other separation methods, dialysis-based filtration is independent from specialized equipment or instrumentation or operator experience.

### STORM-based characterization of filtered Aβ-40 and Aβ-42 protein co-aggregates

Although particle size analysis based on AFM offers the advantage of characterizing the near-native morphology of protein aggregates in a label-free manner, it does not provide chemical specificity especially for co-aggregates amyloid samples in solution. Therefore, we considered the use of molecular labelling to specifically assign the chemical signature of amyloids in a heterogeneous setting. To this end, we employed indirect immunolabelling using primary antibodies followed by fluorophore-conjugated secondary antibodies for antigen detection, which is illustrated in the schematic in Figure 2a. We chose fluorophores Alexa Fluor 647 and Alexa Fluor 568 to label Aβ-42 (red channel) and Aβ-40 (blue channel), respectively. For super resolution imaging, we opted for the stochastic optical resolution microscopy (STORM) which consists of stochastic activation of fluorophores over multiple imaging cycles, allowing for high-precision localization of individual emitters and reconstruction of the underlying structure beyond the diffraction limit (Figure 2b). STORM imaging of co-aggregated samples revealed fibrillar networks of Aβ-42 and clusters of Aβ-40, as illustrated in the single channels in Figure 2c and d, respectively. Clustered assemblies of Aβ-40 oligomers appeared to co-localize with Aβ-42 fibrils, as evidenced by the merged STORM image in Figure 2e. STORM images of the individual channels of Aβ-42 and Aβ-40 in Ch-1 after filtration showed mostly segregated oligomers of both Aβ isoforms (Figure 2f, g). The superimposed STORM image of Aβ-42 and Aβ-40 oligomers of Ch-1 shows a random spatial distribution with no evident co-aggregation (Figure 2h). In contrast, larger fibrillar aggregates of Aβ-42 and agglomerated Aβ-40 assemblies, similarly to the co-aggregated sample, were observed in Ch-2 (Figure 2i and j, respectively). The overlay of both channels of the Aβ aggregates in Ch-2 shows that Aβ-42 and Aβ-40 co-localize (Figure 2k). The STORM images of the dialyzed samples (Ch-1 and Ch-2) in Figure 2f-k indicate that regardless of the chemical nature, oligomers of Aβ were filtered according to their size.

**Figure 2:**
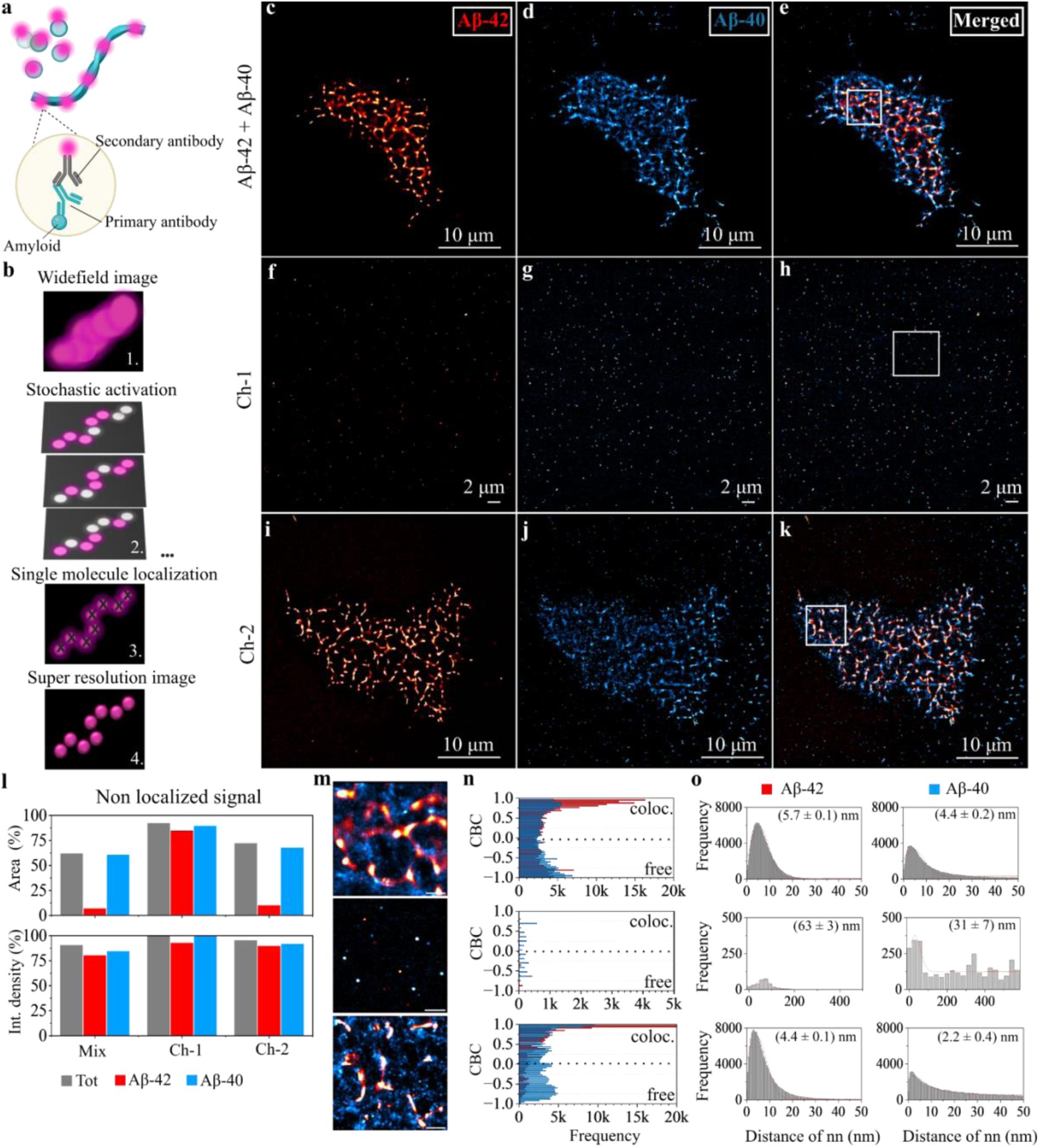
Super-resolution (STORM) imaging of filtered Aβ isoforms. **a,** Schematic of indirect immunostaining strategy using primary antibodies and fluorophore-conjugated secondary antibodies for selective labeling of Aβ aggregates. **b,** Principle of STORM: Localization of individual fluorophore centroids over multiple imaging cycles of randomly activated fluorophores enables imaging beyond the diffraction limit. **c,d,** Representative STORM images of co-incubated Aβ in PBS, showing Aβ-42 and Aβ-40 aggregates labeled with Alexa Fluor 647 (red) and Alexa Fluor 568 (blue), respectively. **e,** Merged STORM image of **c** and **d**, revealing clustering of Aβ-40 on Aβ-42 aggregates. **f–h,** STORM images of Aβ-42 and Aβ-40 oligomers isolated in Ch-1. **i–k,** STORM images of Aβ-42/Aβ-40 co-aggregates isolated in Ch-2. **l,** Quantification of non-colocalized Aβ isoforms using fraction of area and integrated density. **m,** Regions of interest corresponding to magnified areas from **e** (top), **h** (middle), and **k** (bottom), scale bar, 800 nm. **n,** Distribution of the coordinate-based colocalisation (CBC) coefficient, ranging from +1 (complete colocalisation) to −1 (complete segregation). **o,** Intermolecular distance distribution of nearest neighbor molecules derived from CBC analysis showing colocalized Aβ-42 and Aβ-40 species separated by <10 nm, while non-colocalized species shows separation >30 nm. Images were reconstructed with 32 nm pixel size.

The merged STORM images of co-aggregated and filtered samples show areas composed of Aβ-42 and Aβ-40, and regions containing both isoforms co-localizing together (Figure 2e, h, k). Analogous to the standard clinical practice of measuring pure Aβ-40 and Aβ-42 in CSF, we first determined the signal area and density of the pure Aβ isoforms, then performed a detailed colocalisation analysis of the overlapping signals of Aβ-40 and Aβ-42. For image-based quantification of segregated Aβ-40 and Aβ-42 signals, defined as non-colocalized signal, we applied object- and intensity-based colocalisation analysis under the exclusion of signal overlap. The histogram (top) in Figure 2l represents the area fraction (%) of non-colocalized signal (total, Aβ-42 and Aβ-40), calculated from the single-channel STORM images of the respective Aβ isoforms identified in the co-aggregated sample, in Ch-1 and Ch-2. The area fraction of non-colocalized Aβ-42 (red) in STORM images of co-aggregated sample and Ch-2 is approximately 10% and significantly lower compared to non-colocalized Aβ-40 (blue) which is around 50% (Figure 2l, top, left and right). This result suggests clustering of Aβ-40 on Aβ-42 fibrils which extends up to almost of 90% the fibril surface. The visually sparse signals of Aβ-42 and Aβ-40 in Ch-1 is reflected by the high percentage (almost 90%) of non-colocalized signal of both isoforms (Figure 2l, top, middle). In intensity-based colocalisation analysis, the integrated density (%) which is defined as the product of area and mean grey value was determined. The integrated density, represented as histograms in Figure 2l (bottom), shows a high percentage of non-colocalized Aβ-42 signal, similarly to Aβ-40, which is around 75% in aggregates identified in the unfiltered sample and Ch-2. This result contradicts the low area fraction of non-colocalized Aβ-42, although the high integrated density of non-colocalized signal in Ch-1 is consistent with the high area fraction. It is worth noting that intensity measures in STORM must be evaluated carefully, since the detected signal does not scale linearly with fluorophore number. Fluorophore blinking can lead to repeated or missed detections of the same molecule, while variations in photon yield, detection thresholds, and potential overlap between emitters may further introduce bias into intensity measurements. Thus, the intensity in reconstructed STORM images cannot be directly interpreted as a quantitative measure, potentially leading to divergent results.

Although the merged STORM images of co-aggregated and filtered samples (Figure 2e, h, k) can be used to visualize co-localization of Aβ-42 and Aβ-40, quantification of spatial overlap between both isoforms provides a more objective metric for assessing the degree of colocalisation. Therefore, colocalized signals were separately analyzed using the molecular coordinates of the reconstructed super-resolved image, as this method is less prone to biases introduced by artifacts from image acquisition and reconstruction algorithms of STORM. To demonstrate that Aβ-42 colocalizes with Aβ-40 using STORM data, we selected a region of interest (ROI), as shown in Figure 2m, and performed a molecular coordinate-based colocalisation (CBC) analysis, in which the spatial correlation between the signals of Aβ-42 and Aβ-40 is determined by using their molecular coordinates. The CBC analysis compares the pairwise distribution of two species and uses the Spearman rank correlation, defined as CBC value, to assess the strength of their spatial association. The CBC plot corresponding to the ROI of unfiltered Aβ aggregates, shown in Figure 2m (top), revealed a broad distribution of Aβ-42 and Aβ-40 molecules across the full CBC spectrum, ranging from complete colocalisation (+1) to segregation (-1) (Figure 2n, top). The majority of Aβ-42 species exhibited strong colocalisation with Aβ-40, as indicated by positive CBC values ranging from ∼0.7 to 1.0. CBC values between 0.5 and −0.5 were broadly and less populated by Aβ-42, suggesting weak or no spatial correlation with Aβ-40, and a slight increase of Aβ-42 species were detected in the absence of Aβ-40 (CBC values approaching −1). Aβ-40 molecules are more broadly distributed across the CBC spectrum, with only a slight prevalence for strong colocalisation (CBC values close to +1) and complete segregation (CBC values close to −1). Overall, the CBC plot of the co-aggregate region of the unfiltered sample shows a stronger tendency for Aβ-42 than Aβ-40 to colocalize (Figure 2m, top). The CBC plot of Aβ-42 and Aβ-40 oligomers identified in Ch-1, shown in ROI of Figure 2m (middle), indicates spatially uncorrelated molecules of Aβ-42 (CBC values close to -0.5 and -1) and Aβ-40 (CBC values from -0.5 -+0.5) (Figure 2n, middle). The CBC plot corresponding to the ROI aggregate of Ch-2 (Figure 2 m, bottom) exhibited a similar distribution pattern, as observed for the unfiltered ROI aggregate on top of Figure 2m. Most Aβ-42 species colocalized with Aβ-40, as reflected by CBC values were close to +1, whereas only a small fraction of Aβ-42 species exhibited non-colocalized behaviour, with CBC values below −0.5. Again, Aβ-40 species displayed a broad CBC distribution spanning the entire range from +1 to −1, this time with an increased proportion of molecules only showing strong colocalisation with Aβ-42. The CBC plot suggests that the majority of Aβ-42 molecules are completely colocalized with Aβ-40, while the free Aβ-40 molecules tend to cluster around Aβ-42 showing a broad spatial distribution. Overall, the CBC plots provide insights into the local molecular organization of Aβ-42 and Aβ-40 within larger protein assembles, thus serving to locally chemical fingerprint the composition and spatial arrangement of aggregates.

Next, to determine the intermolecular distance between the two Aβ isoforms and assess the potential for long-range protein–protein interactions, we performed a nearest-neighbour distance analysis of paired single-molecule localizations. The distance distributions of Aβ-42 (label, red square) and Aβ-40 (label, blue square) are presented in Figure 2o, corresponding to CBC plots of co-aggregated sample (top), Ch-1 (middle) and Ch-2 (bottom). The distributions follow a slightly skewed distribution. The mean value of the closest intermolecular distance between Aβ-42 and Aβ-40 was below ∼10 nm, as observed in the aggregates of unfiltered sample and Ch-2 (Figure 2o, top and bottom, respectively). This distance range suggests the possibility of direct interaction. Thus, the emergence of these co-aggregates may arise from clustering of Aβ-40 oligomers on Aβ-42 fibrils, potentially through direct interaction. Oligomers in Ch-1 exhibited broad intermolecular distance distributions, with mean values beyond 30 nm, indicating no evident correlation or clustering (Figure o, middle). We hypothesize that this observation may support previous reports on Aβ-40 interfering with Aβ-42 aggregation through direct binding of Aβ-40 on Aβ-42 fibrils^27^. Although we demonstrated that dialysis enables enrichment of Aβ-40 and Aβ-42 oligomers in Ch-1 while retaining larger co-aggregates in Ch-2, it is worth noting that smaller aggregates could still be detected in Ch-1, albeit at very low abundance, as shown in a representative STORM image of Figure S8. To quantitatively assess the filtration efficiency of microdialysis, the ratio of enriched oligomers and other low-order protein aggregates in Ch-1 could be combined with image-based quantification. This complementary approach would provide a more robust evaluation of filtration performance and strengthen the application of microdialysis as a quantitative tool for biochemical analysis.

### Size-selective analysis of Aβ-40, Aβ-42 and tau aggregates in VaD CSF using microdialysis

Building on the promising in the in-vitro findings, we next investigated whether the size selectivity achieved by microdialysis for Aβ samples could be reproduced in clinical samples. Specifically, we assessed the ability of microdialysis to separate Aβ-40 and Aβ-42 protein aggregates in CSF obtained from individuals with vascular dementia (VaD) and AD. The as-received CSF and the filtered fractions in chambers 1 and 2 were characterized using the same analytical workflow as established for the synthetic Aβ proteins. AFM imaging of the as-received CSF obtained from a VaD patient (ID 8080041, Table S1) showed the presence of a mixed population of spherical particles and fibrillar aggregates (Figure 3a). The cross-sectional profile (Fig. 3 b), extracted along the white marker in the magnified AFM region (inset of Fig. 3b), shows the height values of spherical and fibrillar assemblies as local maxima, highlighted as black triangles and grey stars, respectively. According to the cross-sectional profile analysis, the sizes of the spherical particles and fibrils range between ∼10 – 20 nm. The absorption spectra after 48 h of dialysis measured in Ch-1 (yellow) and Ch-2 (magenta) showed again a higher absorption intensity in Ch-1 suggesting a non-equilibriums state of ThT in both chambers (inset of Figure 3c). AFM imaging of the solution in Ch-1, following dialysis, unveiled the presence of a relatively homogeneous population of spherical particles (Figure 3d), while in Ch-2 a mixed distribution of spherical particles and fibrils were found (Figure e, f). Unlike Ch-1, the sizes of spherical particles in Ch-2 varied significantly, ranging from ∼5 to 150 nm. While the smaller spherical assemblies and short fibrils were measured at higher resolution (Fig. 3e), the larger ones were already detectable using a lower resolution AFM (Fig. 3 f). Statistical analysis of the AFM topographs in the respective chambers furthermore revealed that spherical particles, with diameters between ∼ 5–15 nm, were enriched in Ch-1 (mean = 4.8 ± 1.6 nm, black scatter plot, Fig. 3g), while larger aggregates in co-existence with the smaller ones of the same size range as Ch-1 remained confined within Ch-2 (red scatter plot, Figure 3g). This result confirms the size-selective enrichment of spherical particles in Ch-1 after dialysis. Interestingly, no annular oligomers—a key feature associated with AD pathology^16, 42^—were identified in this particular sample (VaD CSF ID 8080041).

**Figure 3:**
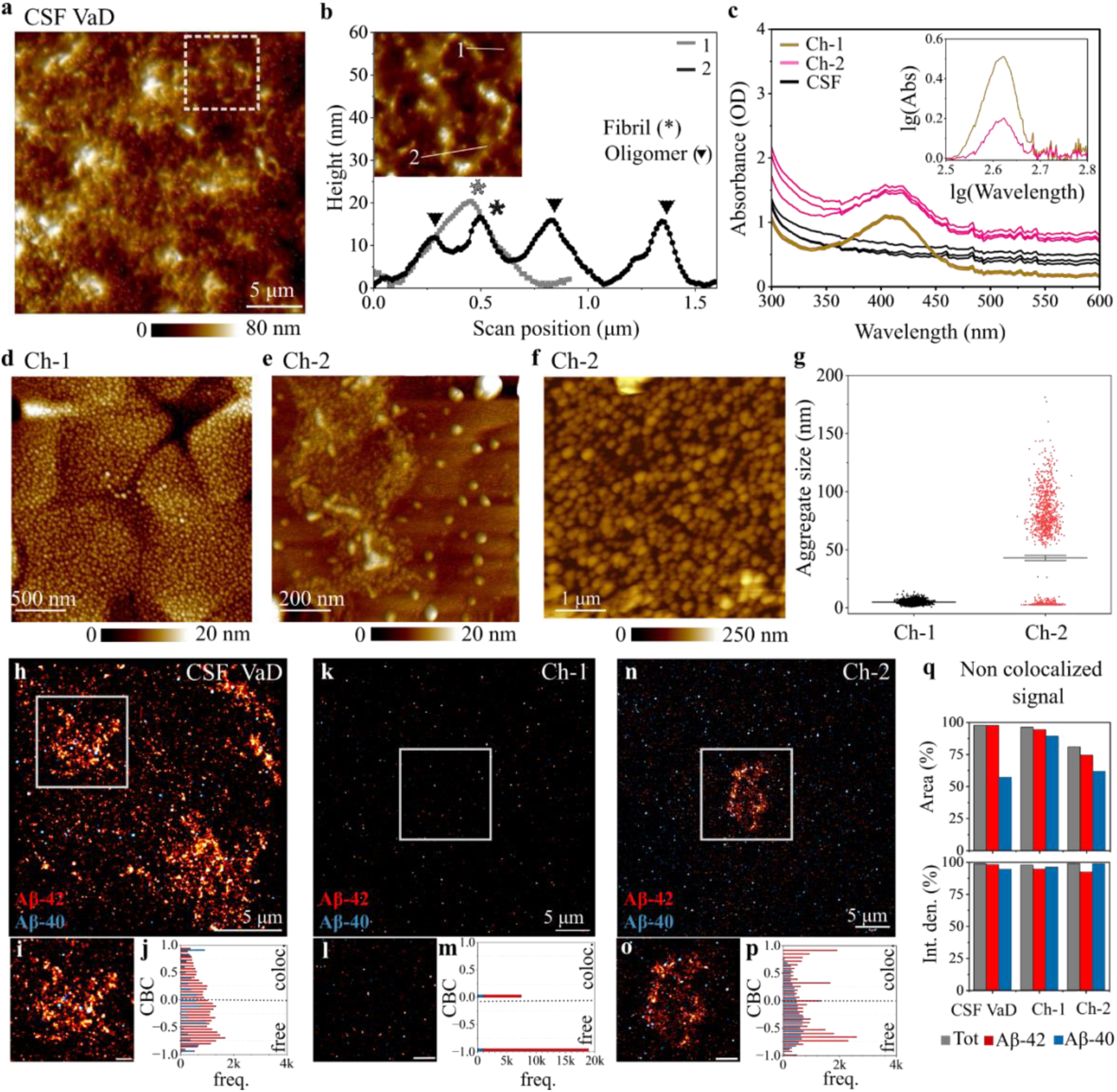
Morphological and super resolution characterisation of Aβ-42 and Aβ-40 aggregates in as-received and dialysis-filtered CSF of VaD. **a,** AFM image of as-received CSF obtained from a patient with VaD. **b,** Cross-sectional height profiles extracted from the inset in **a**, corresponding to the magnified region of interest. **c,** UV–vis absorption spectra of CSF and ThT in Ch-1 (yellow) and Ch-2 (magenta) following dialysis; inset, overlaid spectra after linear background subtraction displayed on a logarithmic scale. **d,** AFM image of spherical particles isolated in Ch-1. **e,f** AFM images of short fibrils, oligomers, and larger spherical particles enriched in Ch-2. **g,** Scatter-box plots showing the size distributions of aggregates detected in Ch-1, with mean size of 4.8 nm ± 1.6 nm (n = 1635), and Ch-2 (n = 681 nm) (black and red, respectively). **h,** STORM images of Aβ in as-received CSF, showing Aβ_42_ aggregates and Aβ_40_ oligomers labelled with Alexa Fluor 647 and Alexa Fluor 568, respectively. **i,** Magnified region from **h**. **j,** CBC distribution of **i,** showing predominantly segregated Aβ-42 and Aβ-40 species with limited local colocalisation. **k,** STORM images of isolated Aβ oligomers in Ch-1 and **l,** corresponding magnified region. **m,** CBC plot of **l,** indicating near-complete spatial segregation. **n,** STORM images of Aβ species enriched in Ch-2 and **o,** corresponding magnified region with **p,** CBC analysis, revealing both colocalized and segregated Aβ-42 and Aβ-40 populations. **q,** Quantification of non-colocalized Aβ-42 and Aβ-40 signals determined as area fraction (top) and integrated density, defined as the product of signal area and mean grey value (bottom). Scale bar, 800 nm. STORM images were reconstructed with a pixel size of 32 nm.

We then performed STORM measurements to detect species of Aβ-40 and Aβ-42 in as-received VaD CSF and in the filtered fractions. STORM imaging of the as-received VaD CSF revealed the presence of Aβ-42 aggregates and Aβ-40 oligomers (Figure 3h). CBC analysis of an aggregate ROI (Figure 3i) indicated a greater number of moderately to strongly segregated Aβ-42 species (CBC values between – 0.5 to -0.8) surrounded by randomly distributed Aβ-40 oligomers (Figure 3j). The STORM image of Ch-1 sample shows sparse point signals of Aβ-42 and Aβ-40 indicative for oligomers (Figure 3k). We performed CBC analysis on a randomly selected ROI of the STORM image of Ch-1 (Figure 3l). The CBC plot of the Ch-1 ROI is not characterized by a distribution but contains only two CBC states for Aβ-42 and Aβ-40: 0 and -1 reflecting uncorrelated or complete segregated Aβ-42 and Aβ-40 molecules (Figure 3m). The shown STORM image of the resolved protein aggregates stemming from Ch-2 (Figure 3n) displays a single Aβ-42 aggregate within a larger number of Aβ-40 oligomers, which is expected to give rise to a different CBC pattern compared to the one of ROI in Figure 3o. Indeed, the CBC plot reveals two distinct populations of Aβ-42 species: one exhibiting strong colocalisation with Aβ-40 (CBC values around +0.9) and another showing moderate segregation (CBC values between −0.5 and −0.7) (Figure 3p). Area fraction analysis of non-colocalized signals, shown as histograms in Figure 3q (top), can be used complementary to the CBC analysis, as it integrates information from the entire image. Herein, the proportion of non-colocalized Aβ-42 is higher than for Aβ-40 in all samples (Figure 3q). The percentage of non-colocalized Aβ-42 is more than 90% in the co-aggregated sample and Ch-1, whereas in Ch-2 only ∼ 75%. Strikingly, we calculated a low fraction for non-colocalized Aβ-40 signal in co-aggregated sample (∼50%), Ch-1 (∼ 90%) and Ch-2 (∼60%), which we expected to be higher when inspecting visually the STORM images (Figure 3h, k, l) and the CBC plots. However, area fraction analysis does not account for intensity, but only for the spatial extent of the signal, potentially underestimating the contribution of non-colocalized species. This is especially true for larger, higher-order oligomer sizes, since fluorescence intensity is dictated by molecular abundance. A reasonable proportion of non-colocalized Aβ-40 could be obtained from the integrated density analysis (Figure 3q, bottom). Collectively, these findings demonstrate that the degree of Aβ-42 and Aβ-40 co-localization in aggregates found in VaD CSF (patient ID 8080041) appears to be lower compared to in-vitro co-aggregated samples and that filtration tends to enrich Aβ oligomers in Ch-1. We next evaluated further whether size-based filtration by dialysis also works for other amyloidogenic proteins, such as tau, in VaD CSF. Using STORM imaging, we identified diverse tau morphologies in VaD CSF from patient 8080002, ranging from long individual fibrils to unstructured protein aggregates (Figure S12 a–d). Following filtration, the near-native morphologies were preserved in both chambers. Ch-1 contained short fibrils, fragmented aggregates, and undefined structures (Figure S12 e–h), whereas Ch-2 retained long fibrils together with additional aggregate morphologies observed in the as-received sample (Figure S12 l–o). These findings strengthen the evidence that microdialysis enables size-based separation of protein aggregates even in patient-derived CSF, independently from the chemical nature and without altering their morphological features.

### Size-selective analysis of nanoscopic Aβ-40 and Aβ-42 co-aggregates in CSF of AD pathology

We then extended the size-selective analysis of Aβ-40 and Aβ-42 in CSF from VaD to an AD patient (ID 8192, Table S). AFM imaging of the as-received AD CSF showed a heterogeneous population of aggregates containing spherical and annular particles (Figure 4a). Of note, the identification and selective characterization of these aggregates is challenging due to their crowded environment. Averaged and background-subtracted absorption spectra of dialyzed AD CSF (48 h) exhibited higher intensity in Ch-1 (yellow) than in Ch-2 (magenta) (Figure 4b). This finding, together with previous spectroscopic results, demonstrates that dialysis delivers consistent equilibrium time across different protein samples using the same membrane type and MWCO. After 48 h of dialysis, we obtained a homogeneous population of spherical and annular particles in Ch-1 with mean size of 5.0 ± 1.8 nm, as shown in the AFM image (Figure 4c). The cross-sectional profile of an annular particle, marked by a red line in the spatially magnified AFM region of enriched particles in Ch-1 (Figure 4d), indicated height values between ∼2 -4 nm (Figure 4e). Statistical analysis of the height distribution of annular particles resulted in an average height value of 5.1 nm ± 0.9 nm (Figure 4f). This value closely aligns with previous cryo-EM single-particle studies, which reported a height of 5.4 nm for annular Aβ structures^43^. AFM imaging of Ch-2 showed the presence of large spherical assemblies (Figure 4g), with height values of ∼50 nm, as indicated by the extracted cross section profile along the white marker (Figure 4h). Quantitative size distribution analysis of AFM images from Ch-1 and Ch-2 revealed a homogenous population of spherical particles in Ch-1, with diameters between ∼5 -10 nm (black scatter plot, Figure 4i) and a heterogenous distribution of small and larger particles in Ch-2 (red scatter plot, Figure 4i). The mean diameter of spherical particles in Ch-1 is 5.0 nm ± 1.8 nm. Collectively, AFM-based characterization of filtered AD CSF demonstrated that microdialysis enables identification and analysis of spherical and annular particles enriched in Ch-1, whose size distribution is consistent with Aβ oligomers^16, 44^. Interestingly, annular oligomers were detected exclusively in AD CSF (ID 8192) but were absent in the VaD CSF sample (ID 8080041). Annular ring structures composed of Aβ have been considered as characteristic oligomers for AD, as they were found primarily in human AD brain samples^42^. They are suggested to span lipid bilayers, thereby disrupting the membrane integrity, and to form ion-channel pores that cause unregulated cellular Ca^2+^ influx^13, 45^. These structural properties are linked to the increased cytotoxicity of annular oligomers.

**Figure 4:**
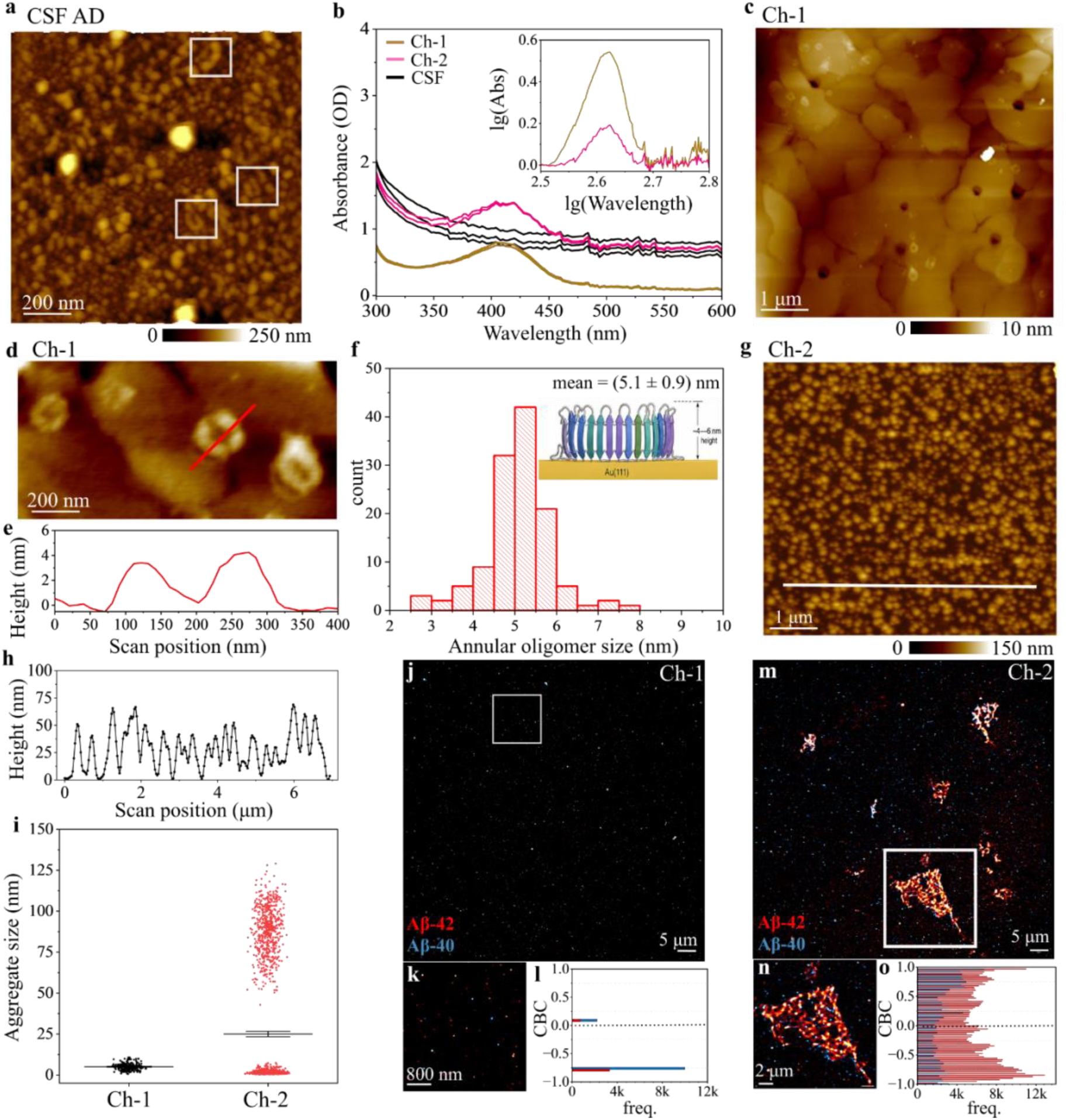
Structural characterisation of as-received and filtered Aβ-42 and Aβ-40 aggregates in CSF of Alzheimer’s Disease. **a,** AFM image of as-received CSF from a patient with AD; white rectangles indicate annular oligomers. **b,** UV–vis absorption spectra of CSF and ThT in Ch-1 and Ch-2 following dialysis; inset, overlaid spectra after linear background subtraction displayed on a logarithmic scale. **c,d,** AFM images of isolated annular oligomers in Ch-1 and corresponding magnified view. **e**, Cross-sectional height profile of a representative annular oligomer extracted from d. **f**, Size distribution of annular oligomers (n = 125) identified in Ch-1. **g,h,** AFM image of spherical particles enriched in Ch-2 and corresponding cross-sectional height profile across the white line indicated in g. **i**, Scatter-box plots showing the size distributions of aggregates detected in Ch-1 (mean = (5.0 ± 1.8) nm, n = 285) and Ch-2 (n = 233) (black and red, respectively). **j,** STORM images of Aβ-42 and Aβ-40 species labeled with Alexa Fluor 647 and Alexa Fluor 568, respectively, in Ch-1, showing predominantly oligomeric species. **k,** Magnified regions from **j**. **l,** CBC plot of **k**, indicating minimal spatial correlation in Ch-1. **m,** Aβ-42 aggregates and Aβ-42/Aβ-40 co-aggregates in Ch-2. **n,** Magnified regions from **m**, with **o,** corresponding CBC graph, showing partial local colocalisation of Aβ-42 and Aβ-40 in Ch-2. STORM images were reconstructed with a pixel size of 32 nm.

Next, we performed STORM imaging of as-received and filtered AD CSF to assess whether dialysis-based filtration separated Aβ oligomers from larger aggregates of Aβ in Ch-2. STORM imaging confirmed the presence of oligomeric Aβ-40 and Aβ-42 in Ch-1 (Figure 4j), as evident in the magnified ROI in Figure 4k. CBC analysis of this ROI resulted in uncorrelated randomly distributed Aβ-40 and Aβ-42 oligomers, with the highest molecule density around CBC values of 0 and -1 (Figure 4l). Consistent with previous CBC analysis of Aβ species in Ch-1 from in-vitro samples and VaD CSF, both isoforms also appeared isolated, with no apparent tendency toward co-aggregation (CBC values around 0 and -1). In contrast, Ch-2 contained larger Aβ-42 aggregates as well as Aβ-40/Aβ-42 co-aggregates exhibiting fibrillar morphology (Figure 4m). The colocalisation of Aβ-40 and Aβ-42 in Ch-2 is heterogeneous, as shown by the STORM image in Fig. 4m. CBC analysis of a selected Aβ-42 aggregate (ROI in Figure 4n) revealed a broad distribution of colocalized and non-colocalized species of both Aβ isoforms (Figure 4o). This CBC pattern will likely differ in other selected ROIs of the STORM image suggesting that CBC patterns are size and morphology dependent. Quantitative image-based statistics, together with CBC analysis, will be required in future to further assess the prevalence of co-aggregates in Ch-2 of filtered AD CSF. Overall, STORM imaging confirmed the presence of oligomeric Aβ-40 and Aβ-42 in Ch-1 and enriched Aβ-42 aggregates as well as Aβ-40/Aβ-42 co-aggregates in Ch-2.

## Discussion

In this study, we have demonstrated a scalable microdialysis-based approach to size-selectively separate Aβ and tau protein aggregates in the CSF of patients clinically diagnosed with vascular dementia and Alzheimer’s disease samples. Our findings confirm that it is now possible to enrich and characterise amyloids within a specific size profile in CSF medium thereby improving the sensitivity of the analytical throughput, thus enabling clearer correlations between Aβ size distributions and dementia pathology. The complementary use of ensemble-level absorbance spectroscopy and single-particle imaging by AFM and STORM provided consistent evidence that the approach can preferentially partition lower molecular weight Aβ species, including monomers and oligomers, from higher molecular weight protofibrils and fibrils. Furthermore, combining co-occurrence and correlation colocalisation analyses allowed us to resolve and precisely quantify differences in the molecular heterogeneity of filtered protein aggregates between chambers 1 and 2. Specifically, filtered oligomers of both Aβ isoforms remained largely segregated, whereas larger retained aggregates were Aβ-42-rich and contained variable proportions of colocalised oligomeric Aβ-40. Application of the method to patient-derived CSF demonstrated its ability to enrich distinct Aβ populations according to their size, while reducing the contribution of larger, non-pathogenic background particles. The size-selectivity of filtered particles can be controlled by the pore size distribution of the dialysis membrane. Owing to the dialysis-based setup, samples are not extensively diluted during filtration unlike chromatography, and fractions can be readily recovered from both chambers, yielding increased concentrations of the respective analytes of interest (oligomers in Ch-1 and fibrils in Ch-2). Interestingly, using the filtration approach we observed that it was feasible to isolate annular shaped Aβ oligomers present in CSF of AD patients. This is an important finding in light of emerging evidence that annular shaped amyloid oligomers represent a more toxic species involved in AD pathology. Furthermore, the ability to selectively enrich such protein aggregates could have direct implications in studying these structures at the atomic scale using imaging technqiues such as cryo-electron microscopy^46^.

In summary, the ability to isolate and characterise Aβ species in a controlled manner according to their physical dimensions represents an important step towards resolving the heterogeneous population of aggregates associated with dementia pathology. Crucially, the enrichment of small oligomeric species may facilitate their detection and structural characterisation, given the proposed neurotoxicity of these species and their potential relevance to disease progression. Our nanoscopic filtration approach can be further exemplified by lecanemab, an emerging anti-amyloid-β antibody that preferentially targets Aβ protofibrils^36^, thus highlighting the importance for selectively studying size and shape of specific protein aggregate species, rather than targeting the broader spectrum of non-toxic amyloid and tau polymorphs in patients samples. Importantly, the versatility and scalability of the filtration approach offer promising opportunities for extension to other biofluids, particularly blood, potentially enabling less invasive and more accessible monitoring of dementia-related protein aggregation.

## Materials and Methods

### Preparation of Aβ solution

Synthetic peptides Aβ-40 and Aβ-42 were purchased from Abcam (AB120479 and AB120301, Cambridge, UK) and prepared according to previous reports. Briefly, 1 mg of peptide was dissolved to 1 mg/ml in 10% (v/v) ammonium hydroxide solution, aliquoted into Eppendorf Protein LoBind tubes (Eppendorf), lyophilized, and stored at -20°C. The lyophilized pellets were dissolved in 60 mM NaOH aiming at a concentration of 0.5 mg/ml. The peptide concentration was determined by UV absorption at 280 nm using the NanoDrop ND 1000 spectrometer and by calculating with the molar extinction coefficient of ε_280_ = 1490 M^-1^cm^-1^, and the molecular weights of Aβ-40 (MW = 4330 Da) and Aβ-42 (MW = 4515 Da). The peptide solutions were then diluted to a total concentration of 5 µM in phosphate-buffered saline (PBS) pH 7.2 – 7.4 (392-0442, Avantor Sciences) and allowed to aggregate at 37°C for 5 days under constant agitation at 400 rpm. For co-aggregated samples, Aβ-40 and Aβ-42 were diluted to 2.5 μM, respectively to obtain an equimolar mixture with the total concentration of 5 μM.

### CSF sample preparation from VaD and AD patients

Cerebrospinal fluid (CSF) samples were obtained from BioIVT. Upon arrival, samples were aliquoted and stored at -80 °C. Patient samples were analysed and characterised by BioIVT. Full details on the clinical evaluation of the patients (diagnosis, patient age, gender, ethnicity, and CSF analysis using biochemical assays) obtained from BioIVT are provided in supporting information. For dialysis, the patient derived CSF samples were diluted at ratio of 1:10 in synthetic CSF (IRHUCSFSYT25ml -52341, Innovative Research, USA).

### Dialysis Setup and absorption measurements

Before use, the equilibrium microdialyser (Harvard Apparatus, USA) was rinsed with MilliQ water. The dialysis membrane made of regenerated cellulose with a molecular weight cutoff of 10 kDa (7415-RC, Harvard Apparatus, USA) was placed inside the chamber body and fixed with the linker. Then, 500 µl of aggregated protein sample was transferred into the chamber on the side of the incorporated linker and closed with the corresponding cap. Next, the chamber was inverted to load 500 µl of Thioflavin T (ThT) solution prepared at a concentration of 30 µM in PBS (392-0442, Avantor Sciences) or CSF (IRHUCSFSYT25ml -52341, Innovative Research, USA) and closed with the other cap. The microdialyser was placed inside a water bath on a thermomixer under constant agitation at 300 rpm for 5 days, which is the time required to reach the equilibrium state where the absorption spectrum of ThT in chamber 1 and chamber 2 overlap. Absorption spectra were recorded with Microplate Reader ClarioStar (BMG Labtech GmbH, Germany). Background subtraction of absorption spectra was performed, as described in^41^. Briefly, average of absorption curve of blank (PBS or CSF), Ch-1 and Ch-2 was calculated, followed by background subtraction with linear function after logarithmic transformation.

### AFM measurements

AFM imaging was performed using the Bruker Multimode 8 instrument and Nanite AFM (Nanosurf, C3000, Switzerland) both operated in tapping mode. A volume of 3 µl of incubated Aβ solution or CSF samples was deposited on gold thin films Au (111) with a thickness of 200 nm on mica substrate (20020020, Phasis, Switzerland) and allowed to air dry for 24 h. AFM topographical images were recorded. Height measurements of structures on the sample were analysed using Nanoscope software ( Bruker) after second-order image flattening and open source software Gwyddion^47^ after levelling using the revolve-arc function.

### Procedure for antibody staining

A volume of 50 µl of aggregated protein or CSF was incubated at room temperature (RT) for 1 h in Poly-D-Lysine (A38904-01, Thermo Fisher Scientific) coated Ibidi µ-Slide 18 Well Glass Bottom plates (240403/3, Ibidi GmbH, Germany) to allow proteins to attach to the surface. Samples were fixed at RT for 30 minutes in 4% formaldehyde in PBS (J60401.AK, Thermo Fisher Scientific), washed 3x with PBS, and blocked in BlockAid (B10710, Thermo Fisher Scientific) for 1 h. Both primary and secondary antibodies were diluted in 1% BSA in PBS (37525, Thermo Fisher Scientific) at a dilution of 1:500. For Aβ-40 protein detection, mouse anti-human Aβ-40 IgG1 (AB20068, Abcam, UK) was used, while for Aβ-42 rabbit anti-human Aβ-42 (AB180965, Abcam, UK) was used. Due to the potential risk for cross-reactivity between the primary antibodies against Aβ-42 and Aβ-40, incubation of primary antibody against the isoform Aβ-40 (anti-Aβ-40) was set for a duration of 16 h (overnight) with the sample at RT to saturate epitopes. The antibody mixture was removed, followed by 2 h of incubation with anti-Aβ-42. Primary antibodies were removed, followed by 3x washes with 1% BSA in PBS before incubation with secondary antibodies anti-rabbit Alexa Fluor @647 (CTK0101, Chromotek) and anti-mouse IgG1 Alexa Fluor @568 (CTK0103, Chromotek) at a dilution of 1:500 and 1:300, respectively for 2 h at RT in the dark. Samples were washed again 4x with 1% BSA in PBS, followed by a final rinse with PBS before adding the blinking buffer for super-resolution microscopy imaging.

### Fluorescence super-resolution microscopy and image quantification procedure

Samples were sealed in Everspark 2.0 buffer (Idylle, UK) and imaged using a Nikon N-STORM microscope (Nikon UK Ltd) with an SR Apochromat TIRF 100X 1.49 NA oil immersion objective lens. For super-resolution, Stochastic Optical Reconstruction Microscopy (STORM) imaging, in order to prevent axial drift during image acquisition, a built-in piezo-electric focus-lock system (perfect focus system) was used. The laser excitation at 647 nm had a peak density (at 100% power) of 1.2 kW/cm^2^ and at 561 nm of 0.55 kW/cm^2^. The emission was collected and passed through a QUAD filter set for TIRF applications (Nikon C-N STORM QUAD 405/488/561/647) comprising laser clean-up, dichroic and emission filters. Fluorescence was detected with an sCMOS Hamamastu Orca Flash 4 v3, with an exposure time of 20 ms. Samples were first excited at 647 nm (for Aβ_42_) and subsequently at 561 nm (for Aβ_40_). The number of frames acquired per image varied between 10,000 to 20,000 or a minimum of 4,000 if bleaching occurred before completion, as commonly observed in smaller aggregates. For patient CSF samples, single images were taken at 10-20% laser power. Images were processed on ImageJ using the Thunderstorm plugin as described below.

### STORM data processing and visualization

Raw image stacks were reconstructed using the ThunderSTORM plugin (version 1.3 or later)^48^ implemented in ImageJ / Fiji^49^. In detail, each frame was initially filtered using the wavelet B-spline segmentation (order 3, scale 2) to enhance features at the size of interest. Candidate molecules were identified in each frame by detecting local maxima with an intensity threshold ranging from 0.5 to 2 times the standard deviation of the noise features which are extracted in the 1^st^ wavelet plane containing only high frequency structures. The approximate localization was determined by the local maximum method with 8-connected neighborhoods. For sub-diffraction localization, the local maxima were then fitted to the integrated Gaussian point spread function (PSF) model using the Maximum Likelihood Estimation algorithm with the initial standard deviation (σ) set to 1.6 pixels. Localization uncertainty was estimated according to the Thompson formula, incorporating photon count, background noise, and pixel size. Drift correction was performed using cross-correlation of localization subsets (2 bins per acquisition). Only localizations with uncertainty in x,y < 40 nm were retained for reconstruction. The Full Width Half Maximum (FWHM) of the PSF (σ_PSF_) was set to below 300 nm for features sizes corresponding to mature fibrils. Corrected localizations were rendered as Average Shifted Histograms (ASH) with magnification of 5.0 and reconstructed pixel size of 32 nm and with the number of shifts in lateral direction set to 2.

### Quantification of non-colocalized signal area of STORM data using object-based colocalisation analysis

Individual fluorescence channels were processed in the same manner and brightness level were adjusted to the same range. Then, a threshold was applied using the same algorithm (Mean or MaxEntropy) for all images to identify signals representing Aβ-40- and Aβ-42-positive objects from background noise. Object-based co-localization analysis was performed using the software Fiji ^49^. The analysis was carried out to quantify the spatial overlap between Aβ-42 and Aβ-40 signals based on thresholded signal areas of individual channels by using the fraction of non-colocalized signal for each individual channel as well as for the combined signal. The degree of spatial overlap between the two channels was determined by calculating the intersection area between the Aβ-42 and Aβ-40 signals using thresholds determined by one suitable algorithm for all images. For each individual channel, the non-colocalized area fraction was calculated as the fraction of the signal area that was not shared with the opposing channel:

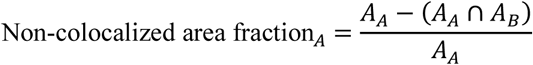

where (*A_A_*) represents the total signal area of channel A and (*A_A_* ∩ *A_B_*) represents the overlapping area between channels A and B. This calculation was performed independently for the Aβ-42 and Aβ-40 channels to determine the proportion of signal uniquely associated with each isoform.

To evaluate the overall fraction of non-overlapping signal relative to the combined structures, the union area of both channels was calculated. The total non-colocalized area fraction was determined as:

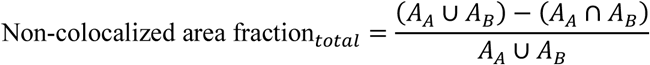

where (*A_A_* ∪ *A_B_*) represents the total area occupied by either channel. This value reflects the proportion of the combined Aβ signal that remains spatially separated, whereas a lower non-colocalized area fraction indicates increased spatial overlap between Aβ-42 and Aβ-40. All analyses were performed on the same regions of interest used for visualization of the merged STORM images. Area-based co-localization measurements were used as a complementary approach to localization-based analyses to assess the spatial association of Aβ-42 and Aβ-40 independent of fluorescence intensity-based measurements.

### Coordinate-based colocalisation (CBC) analysis of STORM data

Colocalisation was quantified using coordinate-based colocalisation (CBC) analysis^50^ implemented in the ThunderSTORM plugin. CBC values were calculated for each localization in channel A relative to channel B using the radial distribution of neighboring localizations within a defined radius (r_max_ = 120 nm). For each localization *i*i, the correlation of cumulative neighbor counts between channels across incremental radii was computed to generate a CBC coefficient ranging from −1 (segregation) to +1 (complete colocalisation).

### Scanning electron microscopy (SEM) image acquisition

Cellulose membrane samples were analyzed using scanning electron microscopy (SEM) to examine surface morphology and microstructural features. Prior to imaging, the membranes were gently rinsed with distilled water and then dried under ambient conditions. Due to the non-conductive nature of cellulose, samples were coated with a thin conductive carbon layer (∼5 nm thickness) using a carbon coater (sputter coating system Leica, Ace2000). This step was performed to reduce charging effects and improve image quality during SEM observation. The coated membranes were mounted onto aluminum stubs using conductive copper adhesive tape, ensuring proper electrical grounding between the sample and the stub. SEM imaging was carried out using a field emission scanning electron microscope (FE-SEM) (Helios Nanolab G3 UC, Thermofisher Scientific) under high vacuum conditions. An accelerating voltage in the range of 2 kV was applied to minimize beam damage to the cellulose structure while maintaining adequate resolution. The working distance was 4 mm. Digital images were recorded using the microscope’s acquisition software.

## Funding

This work was financially supported by the Straub, Naegeli, Chaffee, Bockhoff, and STNF foundations.

## Contributions

M. M designed the microdialyser based amyloid filtration study and conducted the super resolution imaging and quantification experiments. D. P. contributed by supporting M. M on the STORM experiments and was involved in the analysis of the corresponding data. P.N.N conducted the AFM measurements and performed the statistical analysis of the topographic maps. M. M and P. N. N wrote the manuscript with contributions from D.P. P. N.N supervised the project. All authors discussed the results, reviewed and approved the final manuscript.

## Ethics declarations

Human Ethics and Consent to Participate declarations: not applicable.

## Data availability declaration

All data needed to evaluate the conclusions in the paper are present in the paper and/or the Supplementary Materials. The source data for all the statistical plots provided in the paper and in the supplementary file are provided as Source Data files.

## Competing interests

The authors declare no competing interests.

## Notes

### Competing Interest Statement

The authors have declared no competing interest.

### Summary of Updates

The order of authors has been accordingly changed by positioning the corrisponding author in the last position. The corrisponding author was correctly stated in the first version of the manuscript.

## References

1. 2024 Alzheimer’s disease facts and figures. Alzheimers Dement 2024, 20 (5), 3708-3821.

2. Glenner, G. G.; Wong, C. W., Alzheimer’s disease: initial report of the purification and characterization of a novel cerebrovascular amyloid protein. Biochem Biophys Res Commun 1984, 120 (3), 885–90.

3. Grundke-Iqbal, I.; Iqbal, K.; Tung, Y. C.; Quinlan, M.; Wisniewski, H. M.; Binder, L. I., Abnormal phosphorylation of the microtubule-associated protein tau (tau) in Alzheimer cytoskeletal pathology. Proc Natl Acad Sci U S A 1986, 83 (13), 4913–7.

4. Hoglund, K.; Hansson, O.; Buchhave, P.; Zetterberg, H.; Lewczuk, P.; Londos, E.; Blennow, K.; Minthon, L.; Wiltfang, J., Prediction of Alzheimer’s disease using a cerebrospinal fluid pattern of C-terminally truncated beta-amyloid peptides. Neurodegener Dis 2008, 5 (5), 268–76.

5. Palmqvist, S.; Tideman, P.; Mattsson-Carlgren, N.; Schindler, S. E.; Smith, R.; Ossenkoppele, R.; Calling, S.; West, T.; Monane, M.; Verghese, P. B.; Braunstein, J. B.; Blennow, K.; Janelidze, S.; Stomrud, E.; Salvado, G.; Hansson, O., Blood Biomarkers to Detect Alzheimer Disease in Primary Care and Secondary Care. JAMA 2024, 332 (15), 1245–1257.

6. Budd Haeberlein, S.; Aisen, P. S.; Barkhof, F.; Chalkias, S.; Chen, T.; Cohen, S.; Dent, G.; Hansson, O.; Harrison, K.; von Hehn, C.; Iwatsubo, T.; Mallinckrodt, C.; Mummery, C. J.; Muralidharan, K. K.; Nestorov, I.; Nisenbaum, L.; Rajagovindan, R.; Skordos, L.; Tian, Y.; van Dyck, C. H.; Vellas, B.; Wu, S.; Zhu, Y.; Sandrock, A., Two Randomized Phase 3 Studies of Aducanumab in Early Alzheimer’s Disease. J Prev Alzheimers Dis 2022, 9 (2), 197–210.

7. Swanson, C. J.; Zhang, Y.; Dhadda, S.; Wang, J.; Kaplow, J.; Lai, R. Y. K.; Lannfelt, L.; Bradley, H.; Rabe, M.; Koyama, A.; Reyderman, L.; Berry, D. A.; Berry, S.; Gordon, R.; Kramer, L. D.; Cummings, J. L., A randomized, double-blind, phase 2b proof-of-concept clinical trial in early Alzheimer’s disease with lecanemab, an anti-Abeta protofibril antibody. Alzheimers Res Ther 2021, 13 (1), 80.

8. Kamenetz, F.; Tomita, T.; Hsieh, H.; Seabrook, G.; Borchelt, D.; Iwatsubo, T.; Sisodia, S.; Malinow, R., APP processing and synaptic function. Neuron 2003, 37 (6), 925–37.

9. Fowler, S. W.; Chiang, A. C.; Savjani, R. R.; Larson, M. E.; Sherman, M. A.; Schuler, D. R.; Cirrito, J. R.; Lesne, S. E.; Jankowsky, J. L., Genetic modulation of soluble Abeta rescues cognitive and synaptic impairment in a mouse model of Alzheimer’s disease. J Neurosci 2014, 34 (23), 7871–85.

10. Oddo, S.; Caccamo, A.; Shepherd, J. D.; Murphy, M. P.; Golde, T. E.; Kayed, R.; Metherate, R.; Mattson, M. P.; Akbari, Y.; LaFerla, F. M., Triple-transgenic model of Alzheimer’s disease with plaques and tangles: intracellular Abeta and synaptic dysfunction. Neuron 2003, 39 (3), 409–21.

11. Breydo, L.; Uversky, V. N., Structural, morphological, and functional diversity of amyloid oligomers. FEBS Lett 2015, 589 (19 Pt A), 2640–8.

12. Ahmed, M.; Davis, J.; Aucoin, D.; Sato, T.; Ahuja, S.; Aimoto, S.; Elliott, J. I.; Van Nostrand, W. E.; Smith, S. O., Structural conversion of neurotoxic amyloid-beta(1-42) oligomers to fibrils. Nat Struct Mol Biol 2010, 17 (5), 561–7.

13. Sakono, M.; Zako, T., Amyloid oligomers: formation and toxicity of Abeta oligomers. FEBS J 2010, 277 (6), 1348–58.

14. Mastrangelo, I. A.; Ahmed, M.; Sato, T.; Liu, W.; Wang, C.; Hough, P.; Smith, S. O., High-resolution atomic force microscopy of soluble Abeta42 oligomers. J Mol Biol 2006, 358 (1), 106–19.

15. Nirmalraj, P. N.; Schneider, T.; Luder, L.; Felbecker, A., Protein fibril length in cerebrospinal fluid is increased in Alzheimer’s disease. Commun Biol 2023, 6 (1), 251.

16. Kayed, R.; Pensalfini, A.; Margol, L.; Sokolov, Y.; Sarsoza, F.; Head, E.; Hall, J.; Glabe, C., Annular protofibrils are a structurally and functionally distinct type of amyloid oligomer. J Biol Chem 2009, 284 (7), 4230–7.

17. De, S.; Whiten, D. R.; Ruggeri, F. S.; Hughes, C.; Rodrigues, M.; Sideris, D. I.; Taylor, C. G.; Aprile, F. A.; Muyldermans, S.; Knowles, T. P. J.; Vendruscolo, M.; Bryant, C.; Blennow, K.; Skoog, I.; Kern, S.; Zetterberg, H.; Klenerman, D., Soluble aggregates present in cerebrospinal fluid change in size and mechanism of toxicity during Alzheimer’s disease progression. Acta Neuropathol Commun 2019, 7 (1), 120.

18. Yue, T.; Jia, X.; Petrosino, J.; Sun, L.; Fan, Z.; Fine, J.; Davis, R.; Galster, S.; Kuret, J.; Scharre, D. W.; Zhang, M., Computational integration of nanoscale physical biomarkers and cognitive assessments for Alzheimer’s disease diagnosis and prognosis. Science Advances 2017, 3 (7), e1700669.

19. Henry, L.; Bhattacharya, S.; Bergaglio, T.; Pinotsi, D.; Nirmalraj, P. N., Differentiating Alzheimer’s Aβ Isoforms Coaggregated in Cerebrospinal Fluid via Single-Particle Imaging. ACS Chemical Neuroscience 2026.

20. Nirmalraj, P. N.; Schneider, T.; Lüder, L.; Felbecker, A., Protein fibril length in cerebrospinal fluid is increased in Alzheimer’s disease. Communications Biology 2023, 6 (1), 251.

21. Polykretis, P.; Bessi, V.; Banchelli, M.; de Angelis, M.; Cecchi, C.; Nacmias, B.; Chiti, F.; D’Andrea, C.; Matteini, P., Fibrillar structures detected by AFM in the cerebrospinal fluid of patients affected by Alzheimer’s disease and other neurological conditions. Archives of Biochemistry and Biophysics 2025, 770, 110462.

22. Gremer, L.; Scholzel, D.; Schenk, C.; Reinartz, E.; Labahn, J.; Ravelli, R. B. G.; Tusche, M.; Lopez-Iglesias, C.; Hoyer, W.; Heise, H.; Willbold, D.; Schroder, G. F., Fibril structure of amyloid-beta(1-42) by cryo-electron microscopy. Science 2017, 358 (6359), 116–119.

23. Petkova, A. T.; Leapman, R. D.; Guo, Z.; Yau, W. M.; Mattson, M. P.; Tycko, R., Self-propagating, molecular-level polymorphism in Alzheimer’s beta-amyloid fibrils. Science 2005, 307 (5707), 262–5.

24. Kollmer, M.; Close, W.; Funk, L.; Rasmussen, J.; Bsoul, A.; Schierhorn, A.; Schmidt, M.; Sigurdson, C. J.; Jucker, M.; Fandrich, M., Cryo-EM structure and polymorphism of Abeta amyloid fibrils purified from Alzheimer’s brain tissue. Nat Commun 2019, 10 (1), 4760.

25. Henry, L.; Bhattacharya, S.; Bergaglio, T.; Pinotsi, D.; Nirmalraj, P. N., Differentiating Alzheimer’s Aβ Isoforms Coaggregated in Cerebrospinal Fluid via Single-Particle Imaging. ACS Chemical Neuroscience 2026, 17 (3), 550–564.

26. Wägele, J.; De Sio, S.; Voigt, B.; Balbach, J.; Ott, M., How Fluorescent Tags Modify Oligomer Size Distributions of the Alzheimer Peptide. Biophysical Journal 2019, 116 (2), 227–238.

27. Henry, L.; Bhattacharya, S.; Bergaglio, T.; Pinotsi, D.; Nirmalraj, P. N., Differentiating Alzheimer’s Abeta Isoforms Coaggregated in Cerebrospinal Fluid via Single-Particle Imaging. ACS Chem Neurosci 2026, 17 (3), 550–564.

28. Lobanova, E.; Whiten, D.; Ruggeri, F. S.; Taylor, C. G.; Kouli, A.; Xia, Z.; Emin, D.; Zhang, Y. P.; Lam, J. Y. L.; Williams-Gray, C. H.; Klenerman, D., Imaging protein aggregates in the serum and cerebrospinal fluid in Parkinson’s disease. Brain 2022, 145 (2), 632–643.

29. Ray, B.; Reyes, P. F.; Lahiri, D. K., Biochemical studies in Normal Pressure Hydrocephalus (NPH) patients: change in CSF levels of amyloid precursor protein (APP), amyloid-beta (Abeta) peptide and phospho-tau. J Psychiatr Res 2011, 45 (4), 539–47.

30. Yang, T.; Hong, S.; O’Malley, T.; Sperling, R. A.; Walsh, D. M.; Selkoe, D. J., New ELISAs with high specificity for soluble oligomers of amyloid beta-protein detect natural Abeta oligomers in human brain but not CSF. Alzheimers Dement 2013, 9 (2), 99–112.

31. Kaplan, B.; Shtrasburg, S.; Pras, M., Micropurification techniques in the analysis of amyloid proteins. J Clin Pathol 2003, 56 (2), 86–90.

32. Nasir, I.; Linse, S.; Cabaleiro-Lago, C., Fluorescent filter-trap assay for amyloid fibril formation kinetics in complex solutions. ACS Chem Neurosci 2015, 6 (8), 1436–44.

33. Gandhi, A. V.; Pothecary, M. R.; Bain, D. L.; Carpenter, J. F., Some Lessons Learned From a Comparison Between Sedimentation Velocity Analytical Ultracentrifugation and Size Exclusion Chromatography to Characterize and Quantify Protein Aggregates. J Pharm Sci 2017, 106 (8), 2178–2186.

34. Pryor, N. E.; Moss, M. A.; Hestekin, C. N., Unraveling the early events of amyloid-beta protein (Abeta) aggregation: techniques for the determination of Abeta aggregate size. Int J Mol Sci 2012, 13 (3), 3038–3072.

35. Sims, J. R.; Zimmer, J. A.; Evans, C. D.; Lu, M.; Ardayfio, P.; Sparks, J.; Wessels, A. M.; Shcherbinin, S.; Wang, H.; Monkul Nery, E. S.; Collins, E. C.; Solomon, P.; Salloway, S.; Apostolova, L. G.; Hansson, O.; Ritchie, C.; Brooks, D. A.; Mintun, M.; Skovronsky, D. M.; Investigators, T.-A., Donanemab in Early Symptomatic Alzheimer Disease: The TRAILBLAZER-ALZ 2 Randomized Clinical Trial. JAMA 2023, 330 (6), 512–527.

36. Kummer, N.; Cihova, M.; Nirmalraj, P. N., Antiamyloid Antibody Effects on Aβ-42 Protein Aggregates Profiled Using Nanospectroscopy. Chemical & Biomedical Imaging 2026.

37. Tsai, T. H., Assaying protein unbound drugs using microdialysis techniques. J Chromatogr B Analyt Technol Biomed Life Sci 2003, 797 (1-2), 161–73.

38. Sulatskaya, A. I.; Rychkov, G. N.; Sulatsky, M. I.; Mikhailova, E. V.; Melnikova, N. M.; Andozhskaya, V. S.; Kuznetsova, I. M.; Turoverov, K. K., New Evidence on a Distinction between Abeta40 and Abeta42 Amyloids: Thioflavin T Binding Modes, Clustering Tendency, Degradation Resistance, and Cross-Seeding. Int J Mol Sci 2022, 23 (10).

39. Nichols, M. R.; Colvin, B. A.; Hood, E. A.; Paranjape, G. S.; Osborn, D. C.; Terrill-Usery, S. E., Biophysical comparison of soluble amyloid-beta(1-42) protofibrils, oligomers, and protofilaments. Biochemistry 2015, 54 (13), 2193–204.

40. Harper, J. D.; Wong, S. S.; Lieber, C. M.; Lansbury, P. T., Observation of metastable Abeta amyloid protofibrils by atomic force microscopy. Chem Biol 1997, 4 (2), 119–25.

41. Kuznetsova, I. M.; Sulatskaya, A. I.; Uversky, V. N.; Turoverov, K. K., Analyzing thioflavin T binding to amyloid fibrils by an equilibrium microdialysis-based technique. PLoS One 2012, 7 (2), e30724.

42. Lasagna-Reeves, C. A.; Kayed, R., Astrocytes contain amyloid-beta annular protofibrils in Alzheimer’s disease brains. FEBS Lett 2011, 585 (19), 3052–7.

43. Liang, R.; Khursheed, A.; Tahirbegi, B.; Torres-Flores, A. P.; Qi, S.; Tian, Y.; Zhang, H.; Szwedziak, P.; Volkov, V. A.; Darbari, V. C.; Viles, J. H., Amyloid-beta oligomers, curvilinear and annular assemblies, imaged by cryo-ET, cryo-EM, and AFM. Sci Adv 2025, 11 (35), eadx9030.

44. Nirmalraj, P. N.; List, J.; Battacharya, S.; Howe, G.; Xu, L.; Thompson, D.; Mayer, M., Complete aggregation pathway of amyloid beta (1-40) and (1-42) resolved on an atomically clean interface. Sci Adv 2020, 6 (15), eaaz6014.

45. Arispe, N.; Rojas, E.; Pollard, H. B., Alzheimer disease amyloid beta protein forms calcium channels in bilayer membranes: blockade by tromethamine and aluminum. Proc Natl Acad Sci U S A 1993, 90 (2), 567–71.

46. Liang, R.; Khursheed, A.; Tahirbegi, B.; Torres-Flores, A. P.; Qi, S.; Tian, Y.; Zhang, H.; Szwedziak, P.; Volkov, V. A.; Darbari, V. C.; Viles, J. H., Amyloid-β oligomers, curvilinear and annular assemblies, imaged by cryo-ET, cryo-EM, and AFM. Science Advances 2025, 11 (35), eadx9030.

47. Nečas, D.; Klapetek, P., Gwyddion: an open-source software for SPM data analysis. Central European Journal of Physics 2012, 10 (1), 181–188.

48. Ovesny, M.; Krizek, P.; Borkovec, J.; Svindrych, Z.; Hagen, G. M., ThunderSTORM: a comprehensive ImageJ plug-in for PALM and STORM data analysis and super-resolution imaging. Bioinformatics 2014, 30 (16), 2389–90.

49. Schindelin, J.; Arganda-Carreras, I.; Frise, E.; Kaynig, V.; Longair, M.; Pietzsch, T.; Preibisch, S.; Rueden, C.; Saalfeld, S.; Schmid, B.; Tinevez, J. Y.; White, D. J.; Hartenstein, V.; Eliceiri, K.; Tomancak, P.; Cardona, A., Fiji: an open-source platform for biological-image analysis. Nat Methods 2012, 9 (7), 676–82.

50. Malkusch, S.; Endesfelder, U.; Mondry, J.; Gelleri, M.; Verveer, P. J.; Heilemann, M., Coordinate-based colocalization analysis of single-molecule localization microscopy data. Histochem Cell Biol 2012, 137 (1), 1–10.

