## Supporting Information for "Nanoscopic filtration of Alzheimer’s proteins in biofluids"


### Contents


Figure S1: Schematic of workflow.

Figure S2: SEM characterization of 10 kDa regenerated cellulose and 5 kDa cellulose acetate membrane.

Figure S3: Characterization of 5-day incubated and filtered synthetic Aβ-42 peptide (2-day dialysis).

Figure S4: Absorption spectra of 5-day dialysis of in-vitro aggregated Aβ-42.

Figure S5: AFM characterization of Aβ-42 fibrils in Ch-2 and oligomers in Ch-1 (2-day dialysis).

Figure S6: Characterization of 5-day co-incubated and filtered synthetic Aβ-40 : Aβ-42 peptides (2-day dialysis).

Figure S7: AFM measurements on Ch-2 obtained after dialysis of Aβ-40 : Aβ-42 co-incubated sample.

Figure S8: STORM analysis of co-incubated Aβ-40 : Aβ-42 sample after 7-day dialysis.

Figure S9: STORM characterization of Aβ-40 : Aβ-42 aggregates in Ch-1 (2-day dialysis).

Table S10: Details on clinical history of VaD patient 8080041 obtained from BioIVT, Inc.

Figure S11: STORM analysis of CSF VaD patient 8080041 after 7-day dialysis.

Figure S12: Details on clinical history of AD patient 8192 obtained from BioIVT, Inc.

Table S13: STORM analysis of AD patient 8192 after 7-day dialysis.

Figure S14: Evidence for tau in CSF VaD 8080002 based on STORM data.

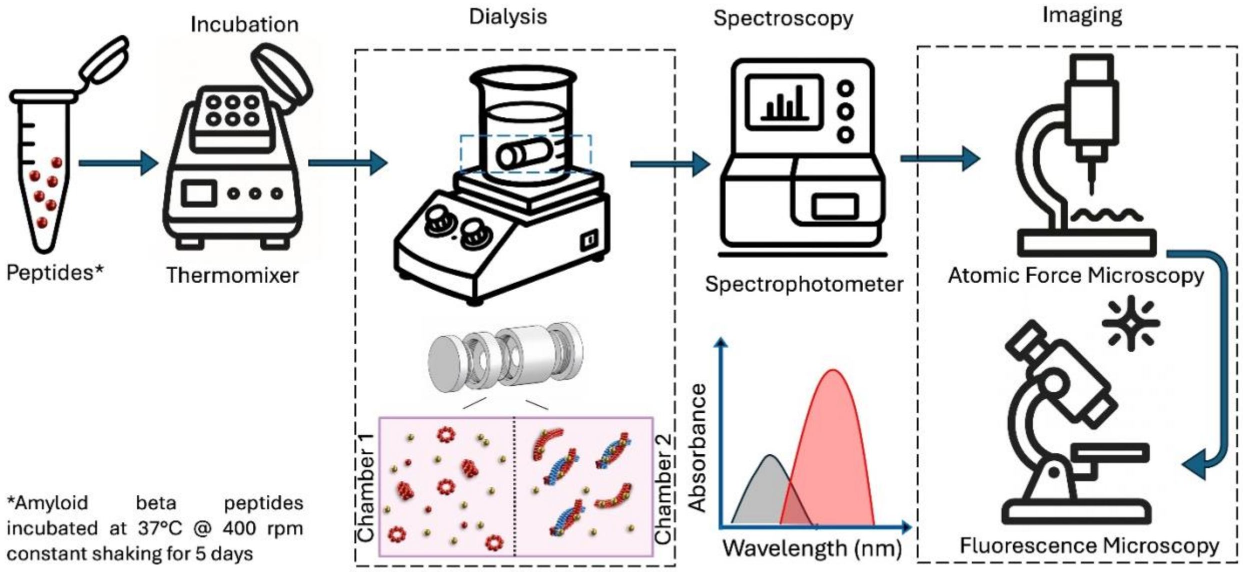



**Figure S1: Schematic of workflow.** Soluble peptides were incubated at 5 µM under constant agitation at 400 rpm for 5 days to form amyloid fibrils. Following dialysis, UV absorption and fluorescence emission spectra of ThT were collected from both dialysis chambers to assess equilibrium, and the samples were further characterized by AFM and fluorescence super resolution imaging. Objects are not shown to scale.

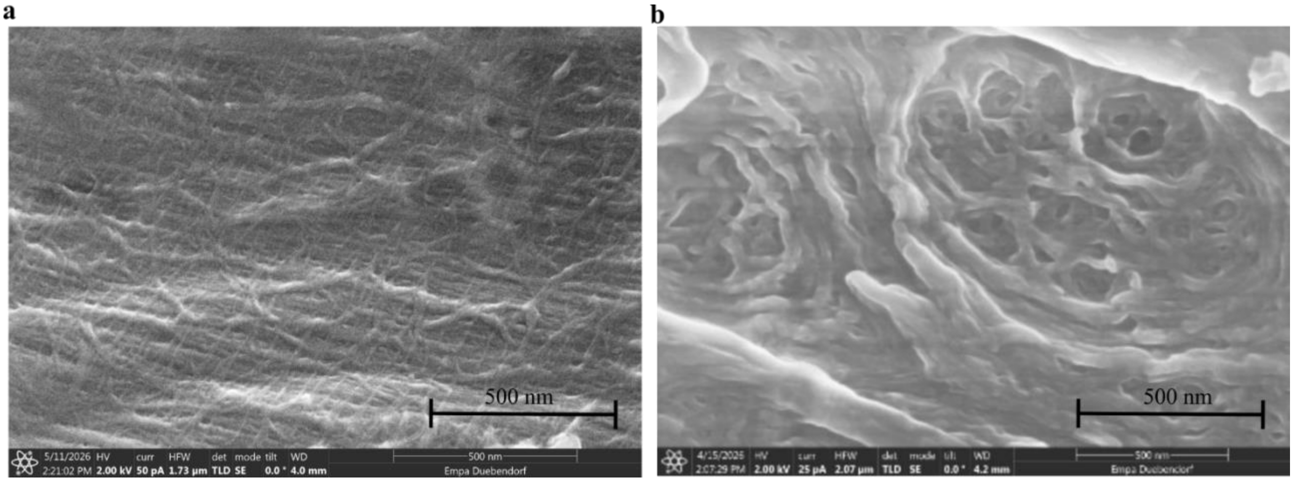



**Figure S2: SEM characterization of 10 kDa regenerated cellulose and 5 kDa cellulose acetate membrane. Membrane material determines surface morphology, including fine structure and pore size. a**, SEM image of a regenerated cellulose membrane with MWCO of 10 kDa showing a dense fibrillar network (estimated pore size <100 nm at a 500 nm scale of 500 nm). **b**, SEM image of cellulose acetate membrane with MWCO of 5 kDa showing a porous surface with pore diameters ranging from approximately 40 to 100 nm.

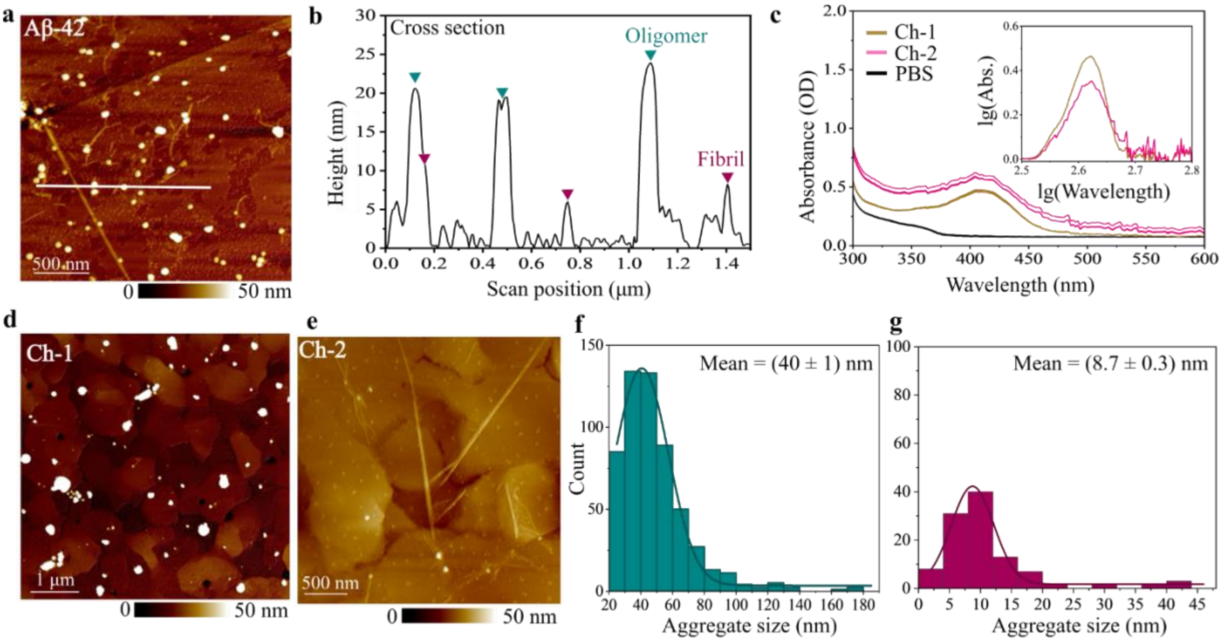


**Figure S3: Characterization of 5 days incubated and filtered synthetic Aβ-42 peptides (2-day dialysis).** **a**, AFM image of Aβ-42 aggregates showing a heterogeneous population of spherical oligomers and fibrils. **b**, Cross-sectional profile of aggregates shown in a, highlighting the distinct heights of spherical oligomers and fibrils. **c**, UV-Vis absorption spectra of ThT in Ch-1 and Ch-2 after 2 days of dialysis. The inset shows background-subtracted absorption curves on a logarithmic scale. **d**, AFM image of spherical particles isolated in Ch-1. **e**, AFM image of Aβ-42 aggregates in Ch-2, showing spherical particles, nodular and linear protofilaments and fibrils. **f**, Size distribution of spherical particles in Ch-1 (n = 558). g. Size distribution of aggregates in Ch-2 (n = 118).

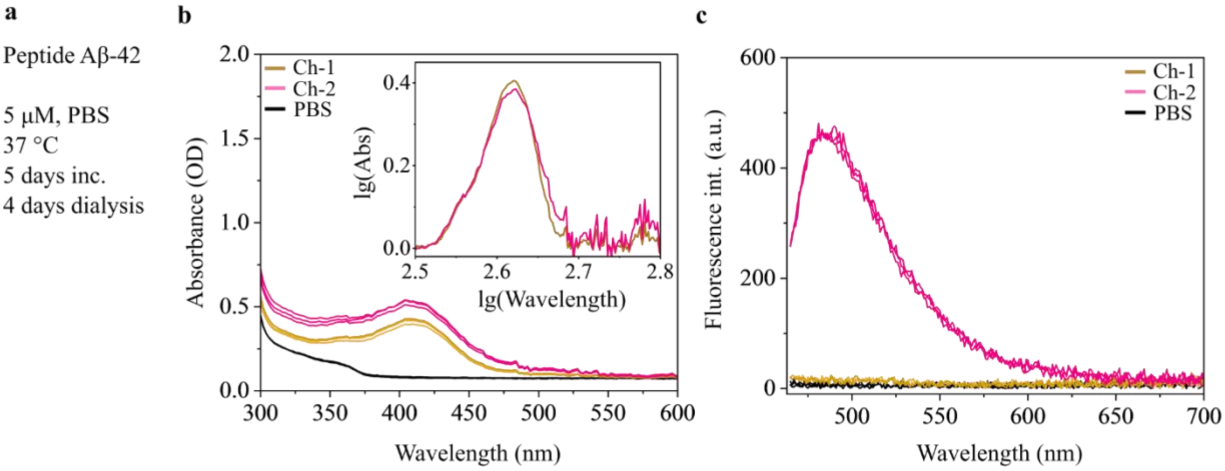


**Figure S4: Absorption spectra of 4-day dialysis of Aβ-42.** **a**, Aggregation conditions used for synthetic Aβ-42 peptide. **b**, UV-Vis absorption spectra of ThT in Ch-1 and Ch-2 after 4 days of dialysis with the inset showing background-subtracted absorption curves of Ch-1 and Ch-2 on a logarithmic scale. The overlap of the spectra indicates that the concentration of free ThT reached equilibrium between the two chambers. **c**, Fluorescence emission spectra of ThT in Ch-1 and Ch-2 after 4 days of dialysis. A strong fluorescence signal is observed only in Ch-2, indicating that ThT is bound to fibrils retained within Ch-2.

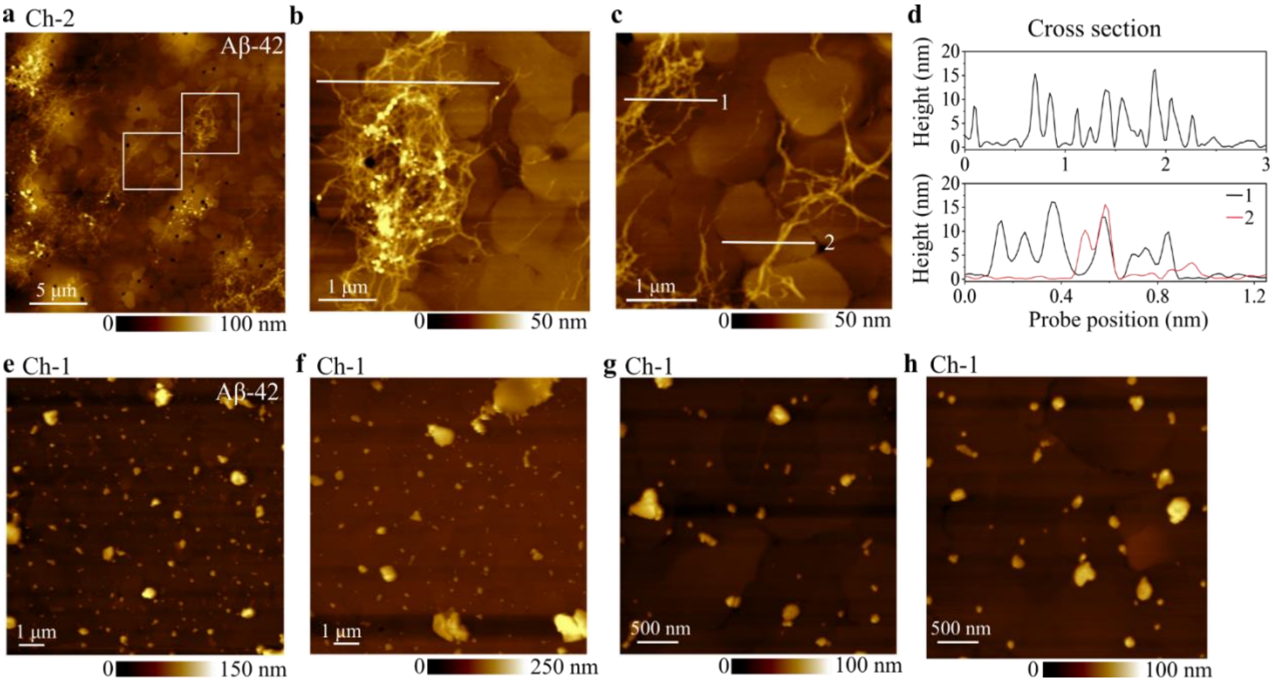


**Figure S5: AFM characterization of filtered synthetic Aβ-42 peptides in Ch-2 and oligomers in Ch-1 (2-day dialysis). a**, Large area AFM image of Aβ-42 fibrils in Ch-2. **b,c** AFM images of zoomed areas of Aβ-42 fibrils **d**, Cross-sectional profile of Aβ-42 fibrils of b (top) and c (bottom), displaying height values between 5 to 15 nm. **e-h,** AFM images used for statistical size distribution analysis of oligomers in S3 f.

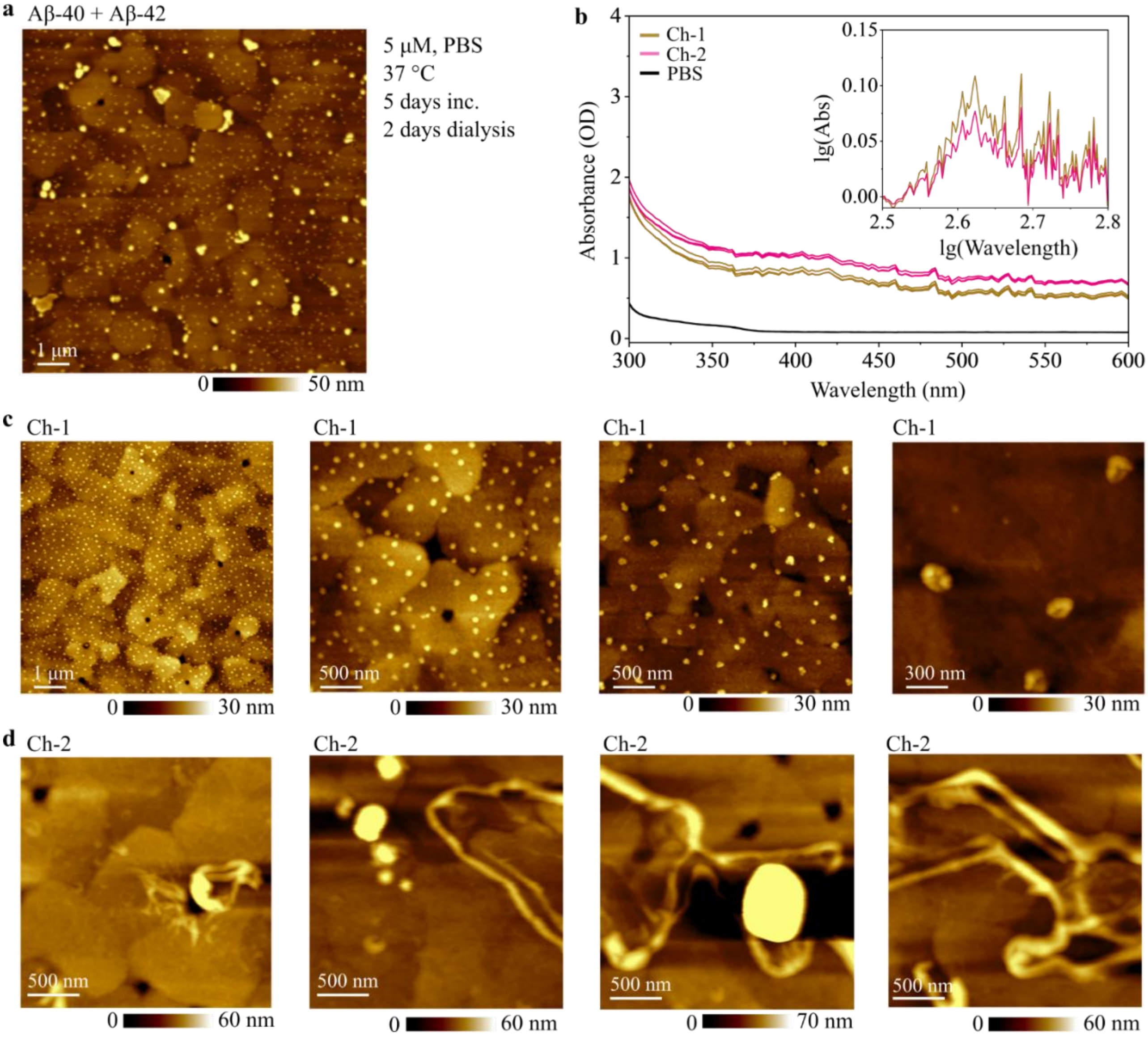


**Figure S6: Characterization of 5 days co-incubated and filtered synthetic Aβ-40 : Aβ-42 peptides (2-day dialysis) using 5 kDa acetate cellulose membrane.** **a**, AFM image of co-aggregated Aβ-40 and Aβ-42, showing a heterogeneous population of spherical particles and short fibrils. **b**, UV-vis absorption spectra of ThT in Ch-1 and Ch-2 after 2 days of dialysis using 5 kDa acetate cellulose membrane. The inset shows the absorption spectra after background subtraction at logarithmic scale. **c**, AFM images of isolated spherical and annular particles isolated in Ch-1. **d**, AFM images of aggregates retained in Ch-2, showing spherical particles, protofibrils and mature fibrils. AFM images are shown after basic line correction using the polynomial function of first order and adjusting the color scale bar.

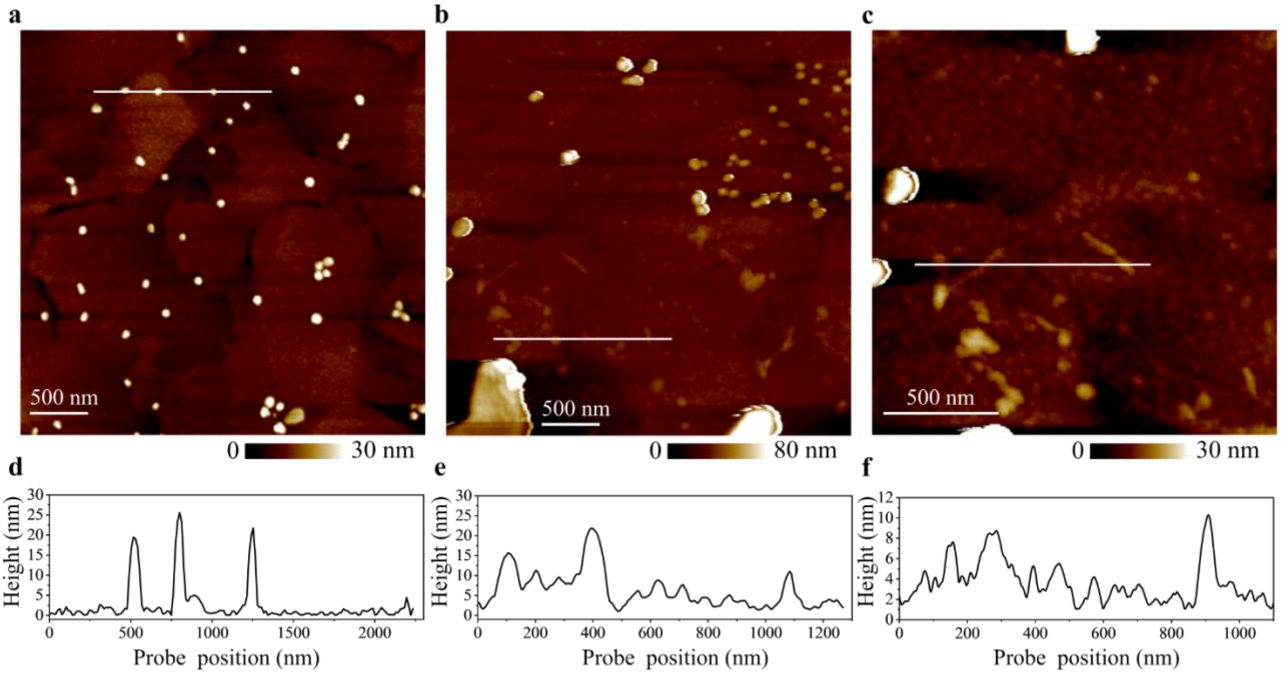


**Figure S7: AFM measurements on Ch-2 obtained of Aβ-40 / Aβ-42 co-incubated sample (2-day dialysis). a-c**, Representative AFM images of aggregates retained in Ch-2, including spherical particles and fibrils. **d-f**, Corresponding cross-sectional height profiles of the AFM images shown in **a–c**, respectively. Cross sectional profiles were extracted after background correction of the AFM images using the Revolve Arc Levelling function in Gwyddion (horizontal direction; radius = 15 px for a and 100 px for b and c) to remove height contributions arising from gold surface islands of the gold/mica substrate.

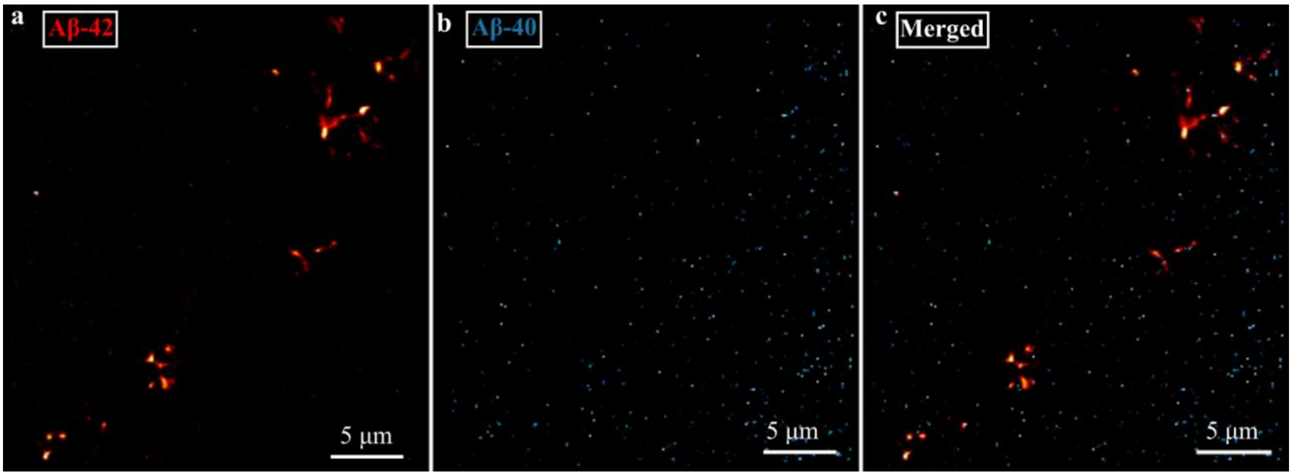


**Figure S8: STORM analysis of in vitro Aβ-42 / Aβ-40 aggregates identified in Ch-1.** Super-resolution images were rendered as average shifted histograms with a pixel size of 32 nm. No post-processing filters were applied. **a–b**, STORM images of Aβ42 and Aβ40 aggregates isolated in Ch-1, showing Aβ-42 and Aβ-40 aggregates labeled with Alexa Fluor 647 (red) and Alexa Fluor 568 (blue), respectively. **c**, Merged STORM image of panels **a** and **b**, revealing clustering of Aβ-40 along short Aβ-42 fibril fragments.

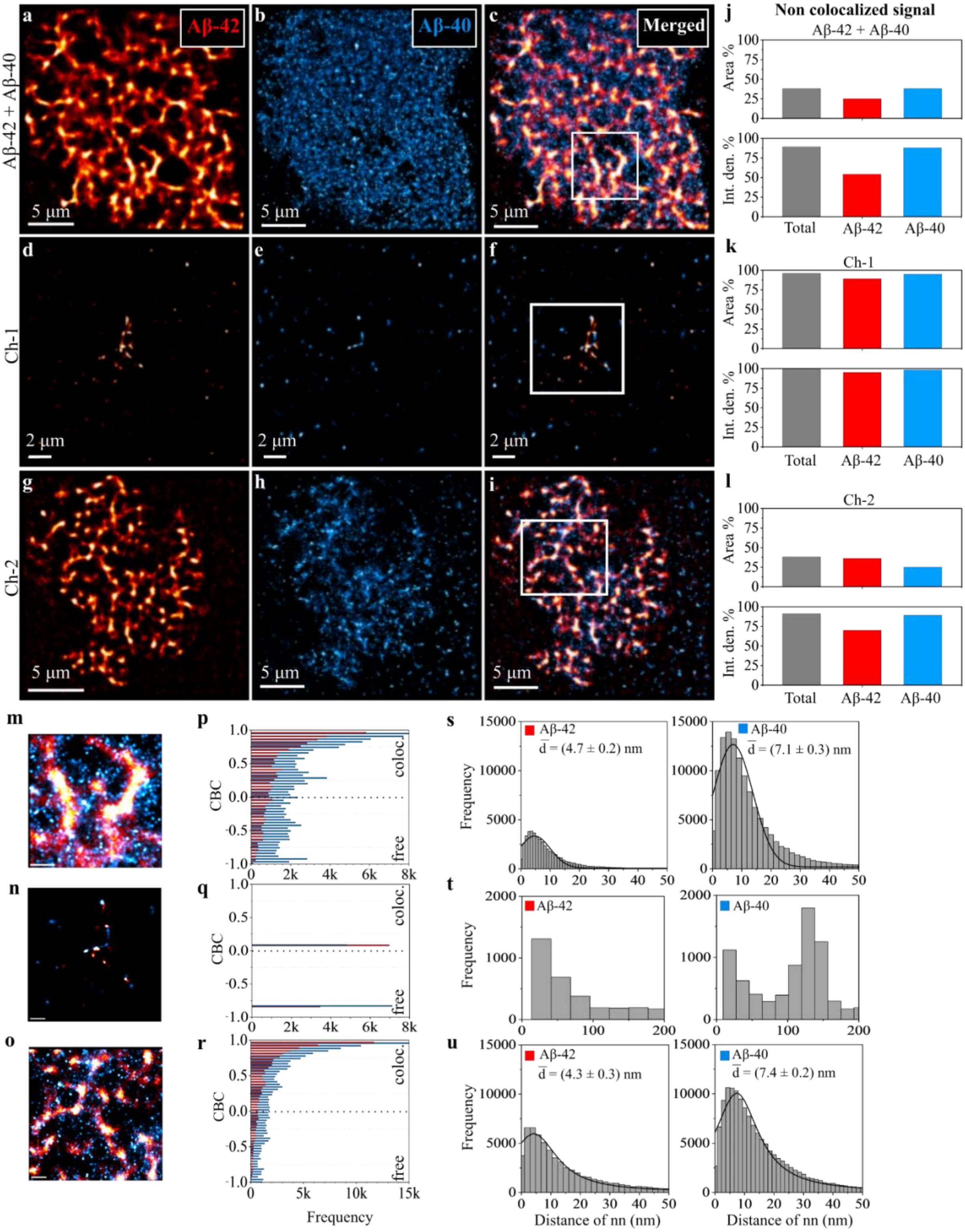


**Figure S9: STORM analysis of co-incubated Aβ-42 / Aβ-40 co-incubated sample after 7-day dialysis.** Super-resolution images were rendered as average shifted histograms with a pixel size of 32 nm. Post-processing filters were applied to retain localizations with lateral uncertainty ($\sigma\_xy$) < 40 nm and point spread function uncertainty ($\sigma\_PSF$) < 300 nm. **a–b**, STORM images of co-aggregated Aβ42 and Aβ40 in PBS, showing Aβ-42 and Aβ-40 aggregates labeled with Alexa Fluor 647 (red) and Alexa Fluor 568 (blue), respectively. **c**, Merged STORM image of panels **a** and **b**, revealing clustering of Aβ-40 along Aβ-42 fibrils. **d–f**, STORM images of Aβ-42 and Aβ-40 oligomers isolated in Ch-1, showing the individual channels and the merged image. **g–i**, STORM images of Aβ-42 and Aβ-40 co-aggregates isolated in Ch-2, including the individual channels and merged image. **j–l**, Quantification of non-colocalized signals of Aβ isoforms based on the fraction of area and integrated density, defined as the product of area and mean gray value. For image analysis, brightness was adjusted to a range of 0–200 for the co-aggregated sample and Ch-2, and 0–100 for Ch-1. Signal thresholds were then determined using the Mean algorithm for the co-aggregated sample and Ch-2, and the MaxEntropy algorithm for Ch-1. **m–o**, Regions of interest corresponding to magnified areas from panel **c** (top), panel **f** (middle), and panel **i** (bottom). Scale bar, 800 nm. **p–r**, Distribution of coordinate-based colocalization (CBC) coefficients, where +1 indicates complete colocalization and −1 indicates complete segregation. **s–u**, Distribution of intermolecular distances of Aβ-42 molecules closest to Aβ-40 (left). mean intermolecular distance was obtained by fitting a Gauss function. Distribution of intermolecular distances of Aβ-40 molecules closest to Aβ-42 (right). Mean intermolecular distance was obtained by fitting a Lorentz curve. Colocalized Aβ-42 and Aβ-40 species were separated by <10 nm.

| Patient ID | Ethnicity | Age | Sex | MMSE score |
| --- | --- | --- | --- | --- |
| 8080002 | Hispanic | 65 | F | 24 |
| 8080041 | Hispanic | 72 | M | 13 |

**Table S10: Details on clinical history of VaD patients 8080002 and 8080041 obtained from BioIVT, Inc.**

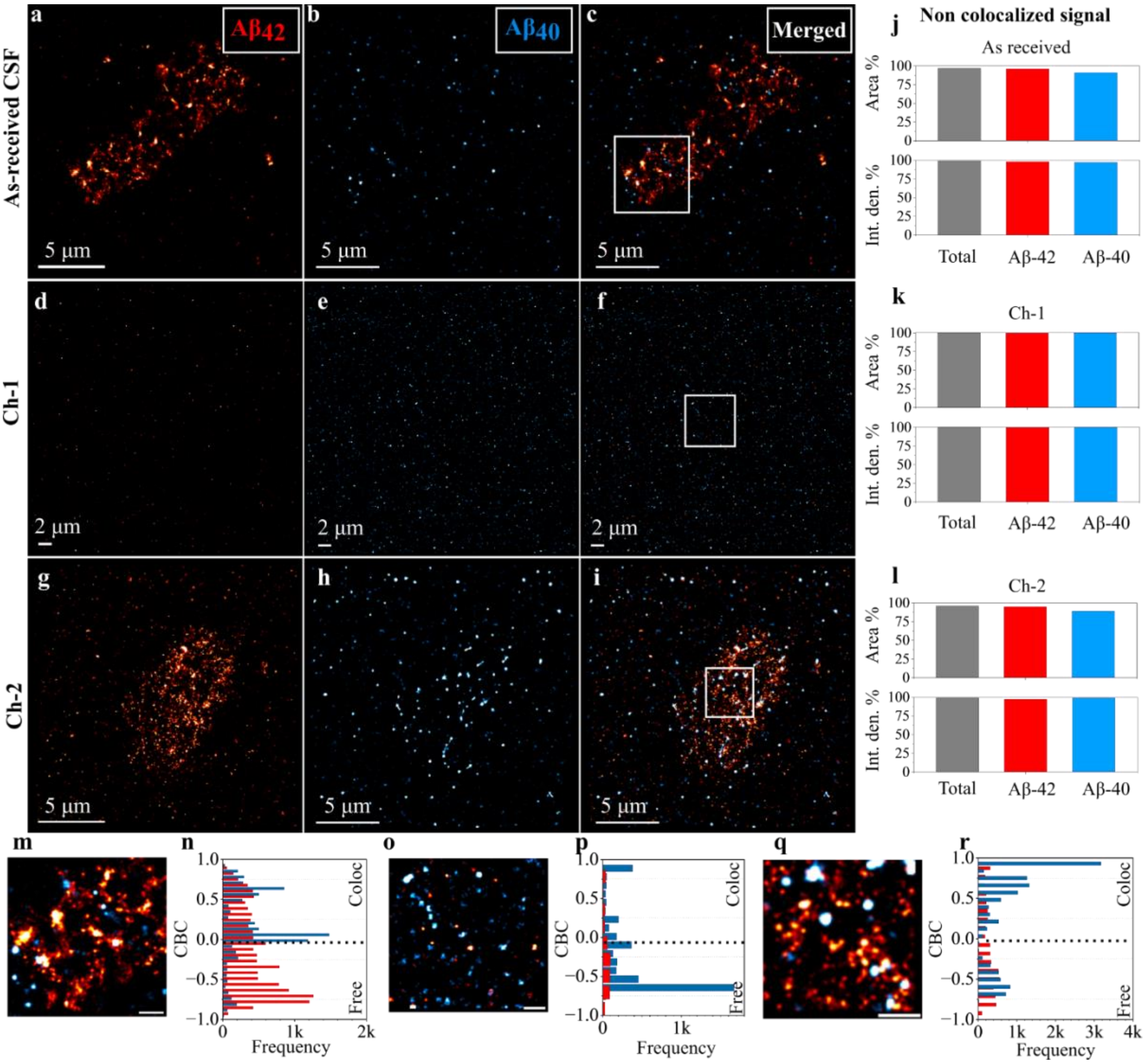



**Figure S11: STORM analysis of CSF-VaD patients after 7 days dialysis.** Super-resolution images were rendered as average shifted histograms with a pixel size of 16 nm. Post-processing filters were applied to retain localizations with lateral uncertainty ($\sigma\_xy$) < 40 nm and point spread function uncertainty ($\sigma\_PSF$) < 500 nm. **a–b**, STORM images of Aβ-42 and Aβ-40 aggregates in as-received CSF extracted from VaD patient 8080041, showing Aβ-42 aggregates and Aβ-40 oligomers labeled with Alexa Fluor 647 (red) and Alexa Fluor 568 (blue), respectively. **c**, Merged STORM image of panels a and b, revealing clustering of Aβ-40 along Aβ-42 aggregates. **d–f**, STORM images of Aβ-42 and Aβ-40 oligomers isolated in Ch-1, showing the individual channels and the merged image. **g–i**, STORM images of Aβ-42 and Aβ-40 co-aggregates isolated in Ch-2, including the channels for the individual detection of Aβ-42 and Aβ-40 and the merged STORM image. **j–l**, Quantification of non-colocalized signals of Aβ isoforms based on the fraction of area and integrated density, defined as the product of area and mean gray value. For image analysis, brightness was adjusted to a range of 0–40 for as-received sample, 0-20 for Ch-1 and 0-50 for Ch-2. Signal thresholds were then determined using the Mean algorithm for the as-received CSF and Ch-2, and the MaxEntropy algorithm for Ch-1. **m, o, q**, Regions of interest corresponding to magnified areas from panel c (top), panel f (middle), and panel i (bottom). Scale bar, 800 nm. **n, p, r,** Distribution of coordinate-based colocalization (CBC) coefficients, where +1 indicates complete colocalization and −1 indicates complete segregation.

| Patient ID | Ethnicity | Age | Sex | MMSE score |
| --- | --- | --- | --- | --- |
| 8192 | African American | 63 | F | 20 |

**Table S12: Details on clinical history of AD patient 8192 obtained from BioIVT, Inc.**

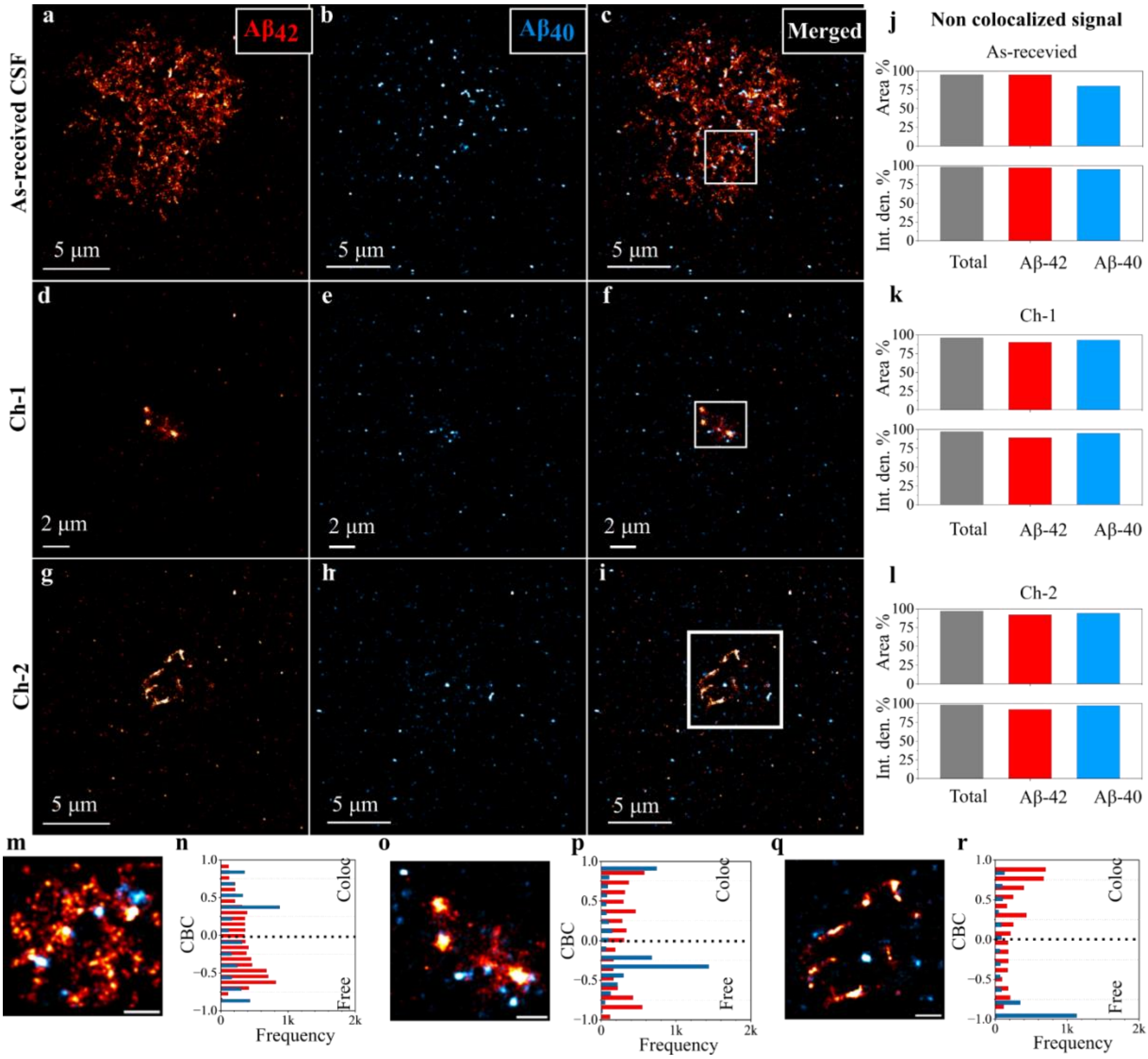


**Figure S13: STORM analysis of CSF-AD patients after 7 days dialysis.** Super-resolution images were rendered as average shifted histograms with a pixel size of 16 nm. Post-processing filters were applied to retain localizations with lateral uncertainty ($\sigma_{xy}$) < 40 nm and point spread function uncertainty ($\sigma_{PSF}$) < 500 nm. **a–b**, STORM images of Aβ-42 and Aβ-40 aggregates in as-received CSF extracted from AD patient 8192, showing Aβ-42 aggregates and Aβ-40 oligomers labeled with Alexa Fluor 647 (red) and Alexa Fluor 568 (blue), respectively. **c**, Merged STORM image of panels a and b, revealing clustering of Aβ-40 along Aβ-42 aggregates. **d–f**, STORM images of Aβ-42 and Aβ-40 oligomers isolated in Ch-1, showing the individual channels and the merged image. **g–i**, STORM images of Aβ-42 and Aβ-40 co-aggregates isolated in Ch-2, including the channels for the individual detection of Aβ-42 and Aβ-40 and the merged STORM image. **j–l**, Quantification of non-colocalized signals of Aβ isoforms based on the fraction of area and integrated density, defined as the product of area and mean gray value. For image analysis, brightness was adjusted to a range of 0–40 for as-received sample, 0-20 for Ch-1 and 0-50 for Ch-2. Signal thresholds were then determined using the Mean algorithm for the as-received CSF, Ch-1 and Ch-2. **m, o, q**, Regions of interest corresponding to magnified areas from panel c (top), panel f (middle), and panel i (bottom). Scale bar, 800 nm. **n, p, r,** Distribution of coordinate-based colocalization (CBC) coefficients, where +1 indicates complete colocalization and −1 indicates complete segregation.

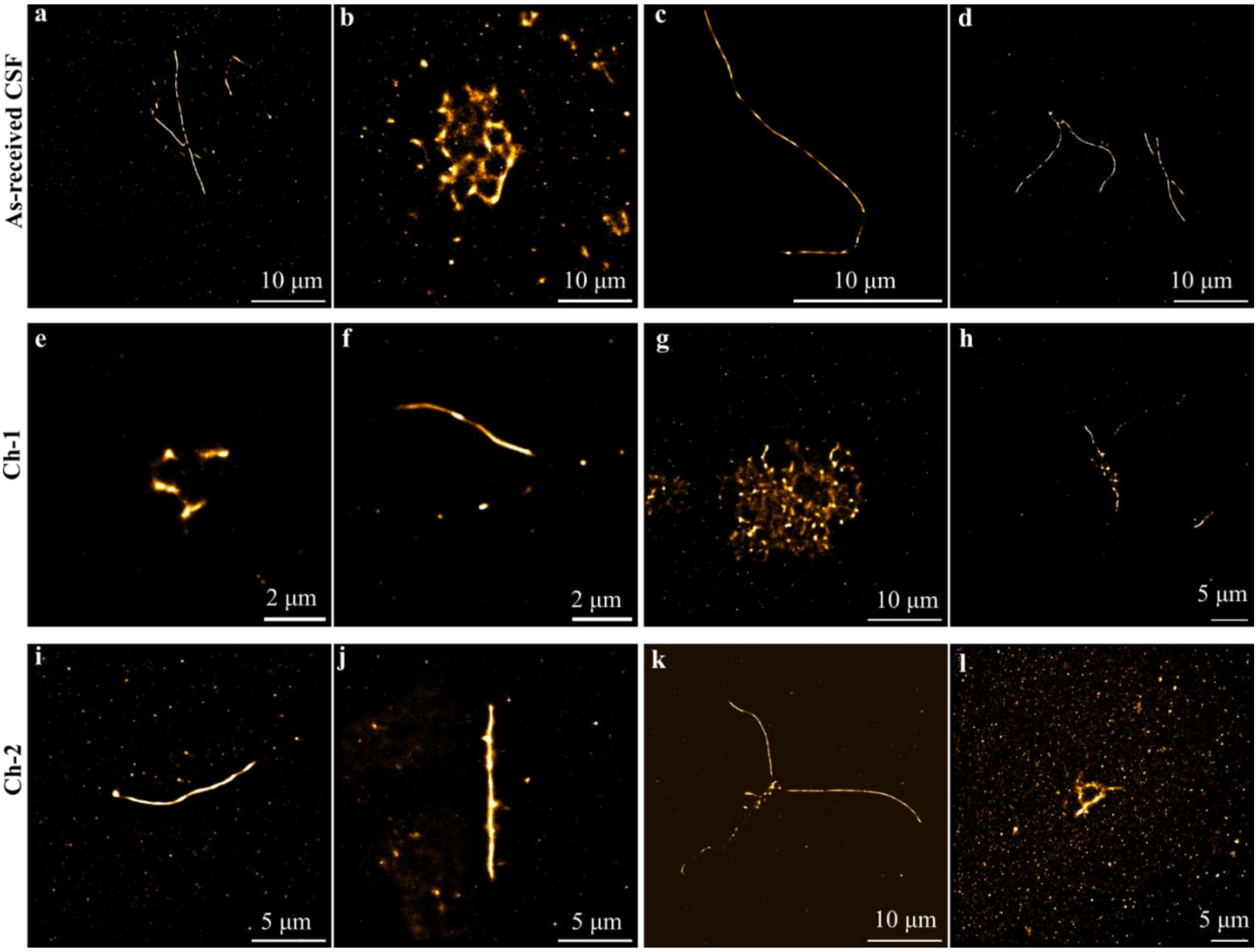


**Figure S14: Evidence for tau in CSF-VaD patient 8080002 based on STORM data.** Super resolution images are visualized as average shifted histograms with a pixel size of 32 nm, without application of post-processing filter cut-off. a-d. STORM images of tau aggregates identified in as-received CSF from VaD patient 8080002, showing a heterogenous population of tau morphologies ranging from spherical assemblies to fibrillar structures. e-h. STORM images of tau species isolated in Ch-1, displaying shorter fibrillar tau and clustered tau fragments. i-l. STORM images of tau species retained in CH-2, showing preservation of fibrillar organization, including long fibrillar structures, shorter fibrils, and oligomeric assemblies. Tau morphology is thus preserved across dialysis, with the structural heterogeneity observed in the as-received CSF retained in both Ch-1 and Ch-2, where Ch-1 contains the smaller sized tau species.
